# Flow matching-based transcript assignment with EBB&Flow

**DOI:** 10.64898/2026.12.04.771369

**Authors:** Christopher Tosh, Jeffrey F. Quinn, Data Science TeamLab, Wesley Tansey

## Abstract

Imaging-based spatial transcriptomics resolves individual transcripts at subcellular resolution, but nearly every downstream analysis first requires those transcripts to be partitioned into cells. Existing segmentation methods miss cells without detected nuclei, improperly merge adjacent cells, and misassign transcripts across cell boundaries, introducing systematic bias and errors into cell typing, differential expression, and spatial analyses. We introduce Ebb&Flow, a self-supervised approach that treats transcript assignment as a continuous transport problem and learns a flow matching model to map transcripts to their correct cell of origin, even if that cell was not captured in the original segmentation. In benchmarks spanning 13 datasets, five commercial platforms, and seven tissue types, Ebb&Flow was the only method tested to consistently lower transcript spillover from nearby cells and best increased concordance with matched single-cell RNA-seq data. Ebb&Flow distinguishes itself from other methods in that it is able to split undersegmented cells and discover de novo cells missed in the original segmentation. Across datasets, we find that current 2D nuclei segmentation approaches lose a median of 53% of cells, which Ebb&Flow subsequently recovers. We show through extensive analyses that these additional cells are biologically plausible, often can be found in the z-stack of the DAPI imaging, and improve the overall structural coherence of tissue regions. Open source code, package, and documentation for Ebb&Flow are publicly available at (https://tansey-lab.github.io/ebbflow).

## Main

Imaging-based spatial transcriptomics (iST) platforms (e.g. MERFISH ^1^, CosMx ^2^, 10x Xenium ^3^, 10x Atera ^4^) now spatially profile hundreds to thousands of genes at subcellular resolution. This has opened a window onto questions that dissociative single-cell assays cannot address, such as how tumor cells and immune infiltrates are organized relative to one another ^5^, which ligand–receptor pairs are signaling in a tissue context ^2,6^, how transcriptional programs vary along anatomical axes ^7,8^, and how cellular niche composition changes with disease progression ^9^. Central to all of these analysis tasks is the need to first map transcripts onto distinct cells.

Assigning transcripts to cells is challenging for many reasons (Fig. 1a). A tissue section images three-dimensional tissue as a two-dimensional projection. Nuclei that lie mostly outside the imaged plane, or stain weakly, go undetected, leaving their transcripts orphaned or absorbed by neighbors, and cells that overlap in the z-stack collapse onto one another. Boundaries drawn from nuclear or membrane stains often merge adjacent cells or truncate cytoplasm. Transcripts also diffuse away from their cell of origin, into extracellular space or across membranes into neighboring cells, an effect we refer to as bleed. These technical errors in processing can lead to systematic errors in biological analyses, if not properly corrected. Transcript bleed, for instance, causes transcript-rich tumor cells to spill over into transcript-poor stromal neighbors, leaving fibroblasts and immune cells at the tumor interface with a spurious tumor signature that grows with proximity. A differential expression test comparing stromal cells inside and outside the tumor bed would mistake this artifact for biology. The same reasoning extends to cell type calling, neighborhood and niche definitions, and ligand–receptor inference, where errors introduced at assignment propagate into every downstream conclusion ^10^.

**Figure 1:**
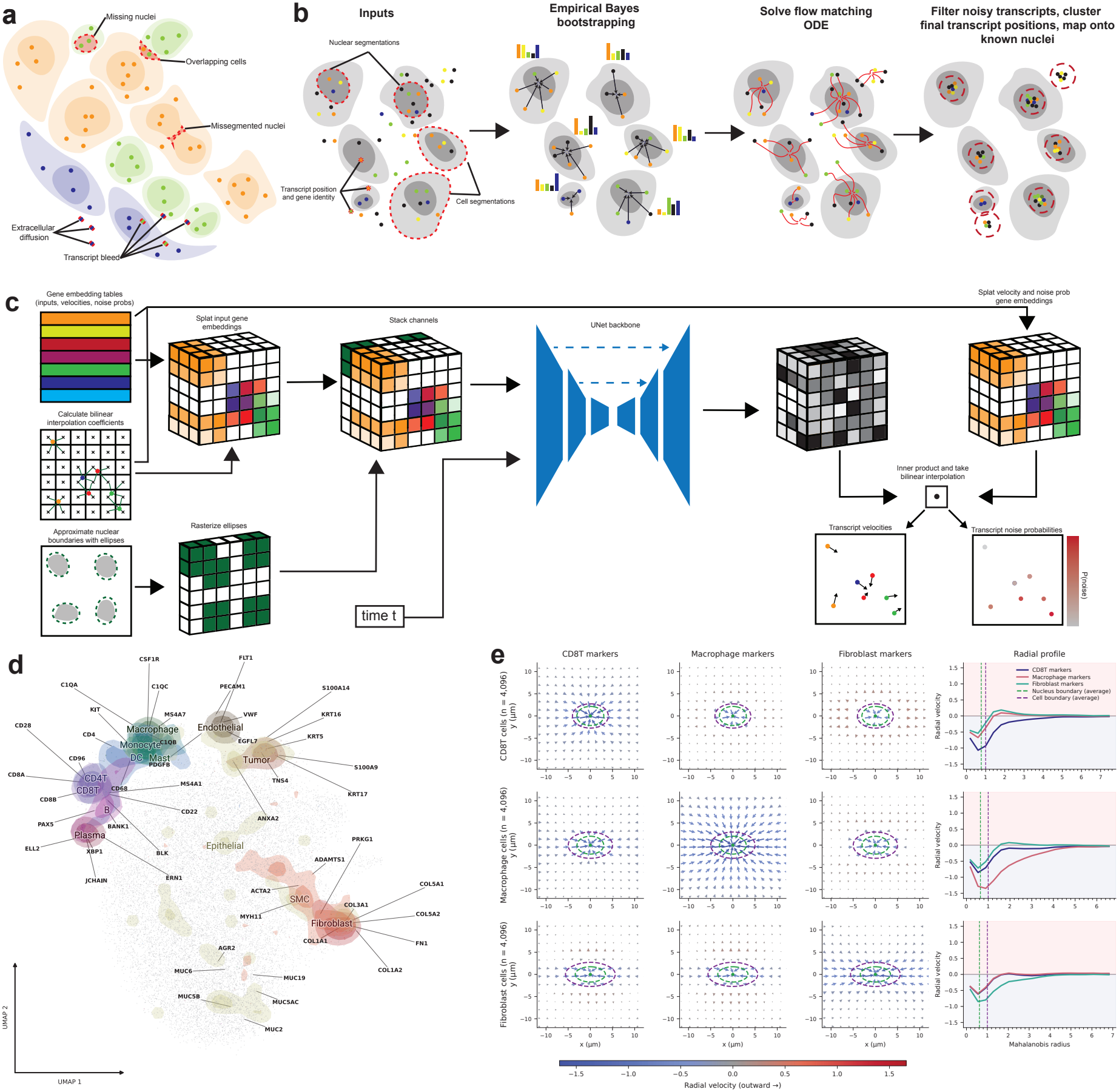
Ebb&Flow reassigns transcripts to cells in imaging spatial transcriptomics via flow matching. **(a)** Imaging-based spatial transcriptomics is plagued by artifacts that corrupt transcript-to-cell assignment such as extracellular diffusion, transcript bleed, missegmented and missing nuclei, and overlapping cells. **(b)** Ebb&Flow method overview. From nuclear segmentations, an initial cell segmentation, and transcripts with gene identities, empirical Bayes bootstrapping resamples each cell’s gene-count distribution to train a flow-matching model transporting transcripts toward their nucleus-of-origin centroid. The flow is integrated as an ODE, and final positions are denoised, clustered, and mapped onto existing nuclei or formed into de novo cells where no nucleus is present. **(c)** Ebb&Flow architecture. Per-gene embeddings are bilinearly splatted onto a grid, stacked with rasterized elliptical nuclei, and passed with time conditioning *t* through a UNet. The output is combined by inner product with velocity and noise gene embeddings and interpolated back to each transcript, yielding per-transcript velocities and noise probabilities. **(d)** UMAP of learned input gene embeddings with cell type density overlays and marker genes annotated. (10x Atera, CESC) **(e)** Velocity fields at *t* = 0, averaged over 4,096 patches per center-cell type (rows) and grouped by marker set (columns). Fields were aligned to the center cell’s principal axes. Dashed ellipses show average nucleus (green) and cell (purple) boundaries. Color encodes signed radial velocity. Radial velocity profiles were plotted against Mahalanobis radius. (10x Atera, CESC).

Existing approaches to transcript assignment span several strategies. Commercial iST platforms, including Xenium and CosMx, acquire morphology stains alongside the transcript channels and apply segmentation algorithms to produce two-dimensional polygons, assigning transcripts to their surrounding polygon. This is fast and interpretable, but leads to bleed, overlap, and segmentation artifacts (Fig. 1a) even with ideal stains. Diffusion places transcripts outside the polygon of the cell that produced them, and no two-dimensional partition can separate overlapping cells or recover out-of-plane nuclei. Probabilistic methods address these limitations by treating assignment as inference over transcript labels. Baysor ^11^ formulates the problem as a Markov random field, and Proseg ^12^ adopts a cellular Potts model in which cells evolve as spatially coherent domains. Both recover cells without relying on membrane stains. However, both rely on fixed parametric forms for transcript composition and cell shape, which limits how well they adapt to tissues where morphology and transcript density vary across regions. Segger ^13^ instead learns the assignment directly, framing it as link prediction on a heterogeneous graph of transcripts and nuclei, supervised by nucleus-localized transcripts. This is an appealing source of supervision, since it requires no manual annotation, though it also shapes what the model sees during training. Cells with no detected nucleus, or with cytoplasm distant from any nucleus, contribute little to the training signal, and these are among the cases where assignment is most uncertain.

In this work we introduce Ebb&Flow (<u>E</u>mpirical <u>B</u>ayes <u>B</u>ootstrapping with Flow matching), an end-to-end transcript assignment method compatible with any iST platform. Ebb&Flow trains a flow matching model that operates on entire image patches rather than on individual transcripts or edges, so the assignment for a region is produced jointly under a model of the whole local context. Like Segger, Ebb&Flow is supervised by nucleus-localized transcripts, but it bootstrap-samples whole synthetic patches from an empirical prior over transcript configurations. This exposes the model to arrangements that are rare or absent in any single tissue section. Because Ebb&Flow is trained to move transcripts toward nuclei it may not see, it can also split merged cells and recover de novo cells whose nuclei fall outside the imaged plane or were missed by segmentation. On benchmarks across 13 datasets spanning five commercial iST technologies and seven tissue types, Ebb&Flow consistently reduced transcript contamination and improved downstream analyses relative to existing methods. On a curated atlas of blood vessels across nine lung tissue samples, the cells Ebb&Flow recovered de novo restored the endothelial to smooth muscle to fibroblast layering of the vessel wall.

## Results

### A flow matching approach to the transcript assignment problem

Ebb&Flow is a self-supervised framework for assigning iST transcripts to cells that remains reliable under segmentation uncertainty and imperfect nucleus detection. Training targets are generated by an empirical Bayes bootstrapping strategy (Fig. 1b, Supplementary Video 1) that treats transcripts inside nuclei as reliable markers of cell identity. We resample each nucleus’s gene counts to generate synthetic transcripts, place them within that cell’s segmentation with random spatial perturbations (Methods), and train a model to transport each one back to its nucleus. Because its supervision comes entirely from resampled nuclear transcripts, Ebb&Flow requires no external labels and adapts naturally to dataset-specific spatial structure.

To scale training and inference, Ebb&Flow operates on local spatial patches typically spanning tens or hundreds of cells and performs inference jointly across thousands of transcripts within each patch. This joint formulation uses the relative spatial context to resolve ambiguous transcript assignments in densely packed tissue.

To account for technical errors in iST, Ebb&Flow introduces systematic noise into the training data. To capture cells missed during nuclear segmentation, Ebb&Flow uses a nuclear dropout approach. After sampling, a random subset of nuclei is hidden from the model’s input, simulating failed DAPI detection, while their transcripts keep their original targets. The model must then recover those cells from their transcripts alone. We additionally displace a fraction of transcripts into neighboring cells to emulate cross-cell contamination, and inject fully synthetic noise transcripts that are spatially biased toward the intercellular space and drawn from a gene distribution derived from the sampled patch (Methods). Using these synthetic patch-level data, Ebb&Flow learns a flow matching model ^14,15^ that moves each transcript continuously toward the centroid of its nucleus of origin, conditioning jointly on every transcript and observed nucleus in the patch.

The flow matching model is parameterized by a convolutional architecture with self-attention that operates on gridded representations of each patch (Fig. 1c). Each gene is associated with learnable embeddings, which are splatted onto a spatial grid via bilinear interpolation and stacked with a rasterized elliptical approximation of the observed nuclei to form a multi-channel image. Conditioned on the flow time *t*, this image is passed through a UNet backbone ^16,17^ whose output is combined by inner product with separate velocity and noise gene embeddings and then bilinearly interpolated back to each transcript’s location. This yields, for every transcript, a two-dimensional velocity vector and a probability that the transcript is noise.

At inference time, the learned flow is applied to observed iST data on a patch-by-patch basis, and transcripts are transported by numerically integrating the associated flow matching ODE from their measured positions to their inferred destinations (Fig. 1b). Ebb&Flow then filters out transcripts flagged as noise, clusters the remaining transcripts at their final positions, and maps each cluster onto an existing nucleus if one is present, or instantiates it as a de novo cell otherwise, yielding the final transcript-to-cell assignments (Methods).

Empirically, we find the representations learned by Ebb&Flow reflect biologically meaningful structure. As an illustrative example, we examined its learned representations on a 10x Atera cervical cancer dataset ^18^. A UMAP of the input gene embeddings organizes canonical markers by cell type, recovering coherent immune, stromal, epithelial, and tumor programs without any cell type supervision (Fig. 1d). The velocity field also carries cell type structure. Averaging the initial transcript velocities over thousands of patches, aligned to each center cell’s principal axes, shows that transcripts within a cell are transported inward toward its nucleus, with the cell’s own marker genes pulled most strongly (Fig. 1e). Radial velocity profiles, measured as a function of Mahalanobis distance from the cell center, show that this distinction sharpens beyond the cell boundary. Markers of other lineages have velocities that fall to near zero or turn weakly outward, while the cell’s own markers continue to be drawn inward out to several times the cell radius. We see a similar behavior for the noise fields, with a cell’s own markers less likely to be called noise than markers of other types (Supplementary Fig. 1). Moreover, these behaviors generally hold across other iST datasets and cell types (Supplementary Figs. 2 and 3, Supplementary Videos 2 and 3). Together, these results demonstrate that Ebb&Flow learns biologically meaningful internal representations of transcript origin, and that these representations yield biologically sensible inferences.

**Figure 2:**
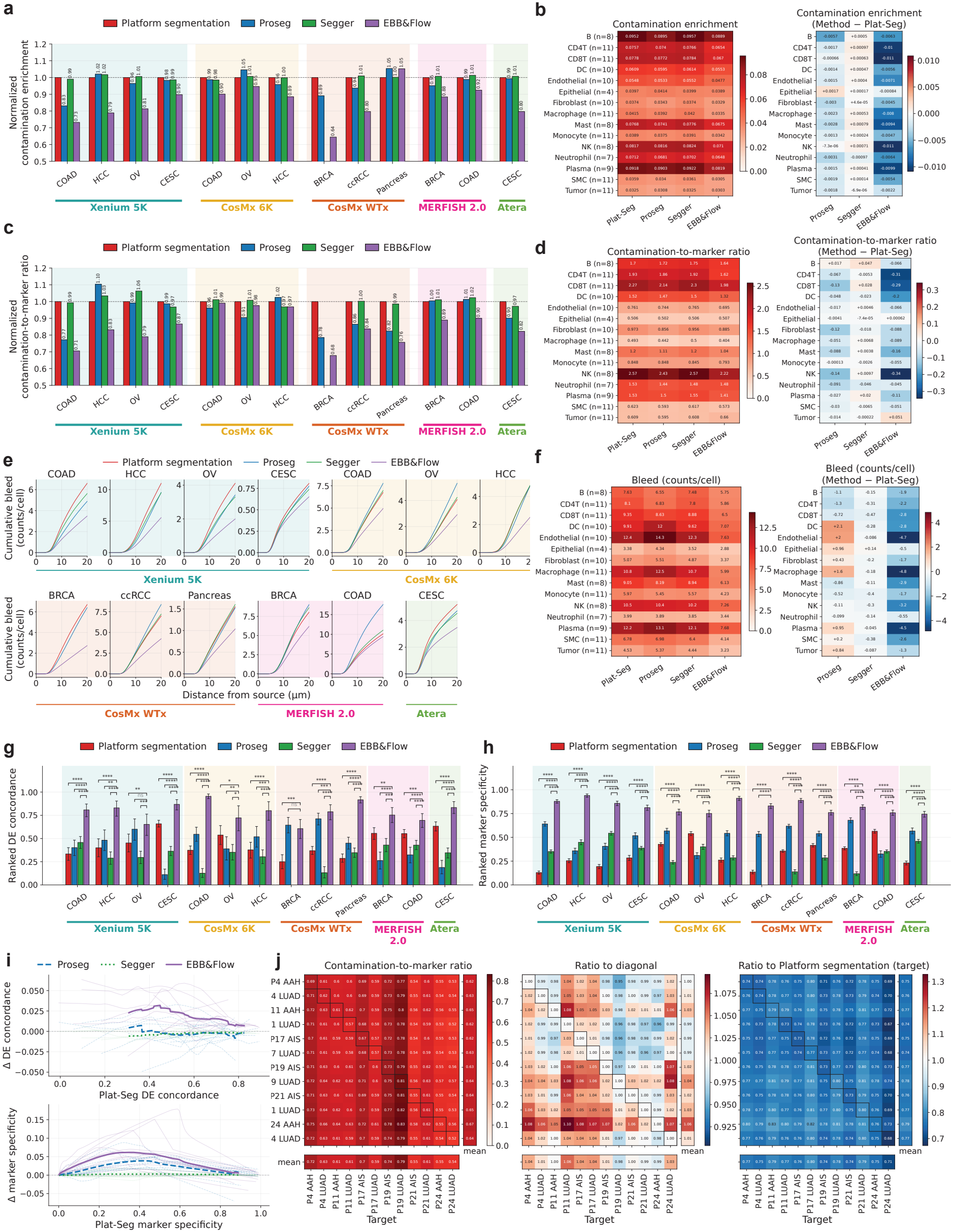
Benchmarking transcript assignment and segmentation on 13 datasets across five iST platforms. Datasets are grouped by platform (shading and brackets). **(a**,**c)** Contamination enrichment (a) and contamination-to-marker ratio (c), averaged over cell types and shown relative to platform segmentation (dashed line). **(b**,**d**,**f)** Metrics stratified by cell type and averaged on datasets that have results for all methods. Left: raw metric values. Right: difference from platform segmentation. Panels are contamination enrichment (b), contamination-to-marker ratio (d) and bleed at 20 *µ*m (f). *n* denotes datasets per cell type. **(e)** Cumulative bleed plotted against distance from the nearest cell of the correct type. **(g**,**h)** Mean ranking (best, 1; worst, 0) for DE concordance (g) and marker specificity (h), with 95% bootstrap confidence intervals. *p*-values denote one-sided paired Wilcoxon tests comparing Ebb&Flow to other method (* *p <* 0.05, ** *p <* 0.01, *** *p <* 0.001, **** *p <* 10^*−*4^, ns not significant). **(i)** Difference from platform segmentation against the platform segmentation value, for DE concordance (top) and marker specificity (bottom). Thin lines are per-dataset LOWESS fits. Thick lines are cross-dataset means. **(j)** Contamination-to-marker ratio for Ebb&Flow models trained on one sample of a 12-sample lung adenocarcinoma progression cohort and applied to each other sample. Left: raw ratio value. Middle: ratio relative to diagonal (target-trained) model. Right: ratio relative to platform segmentation performance on the target tissue.

**Figure 3:**
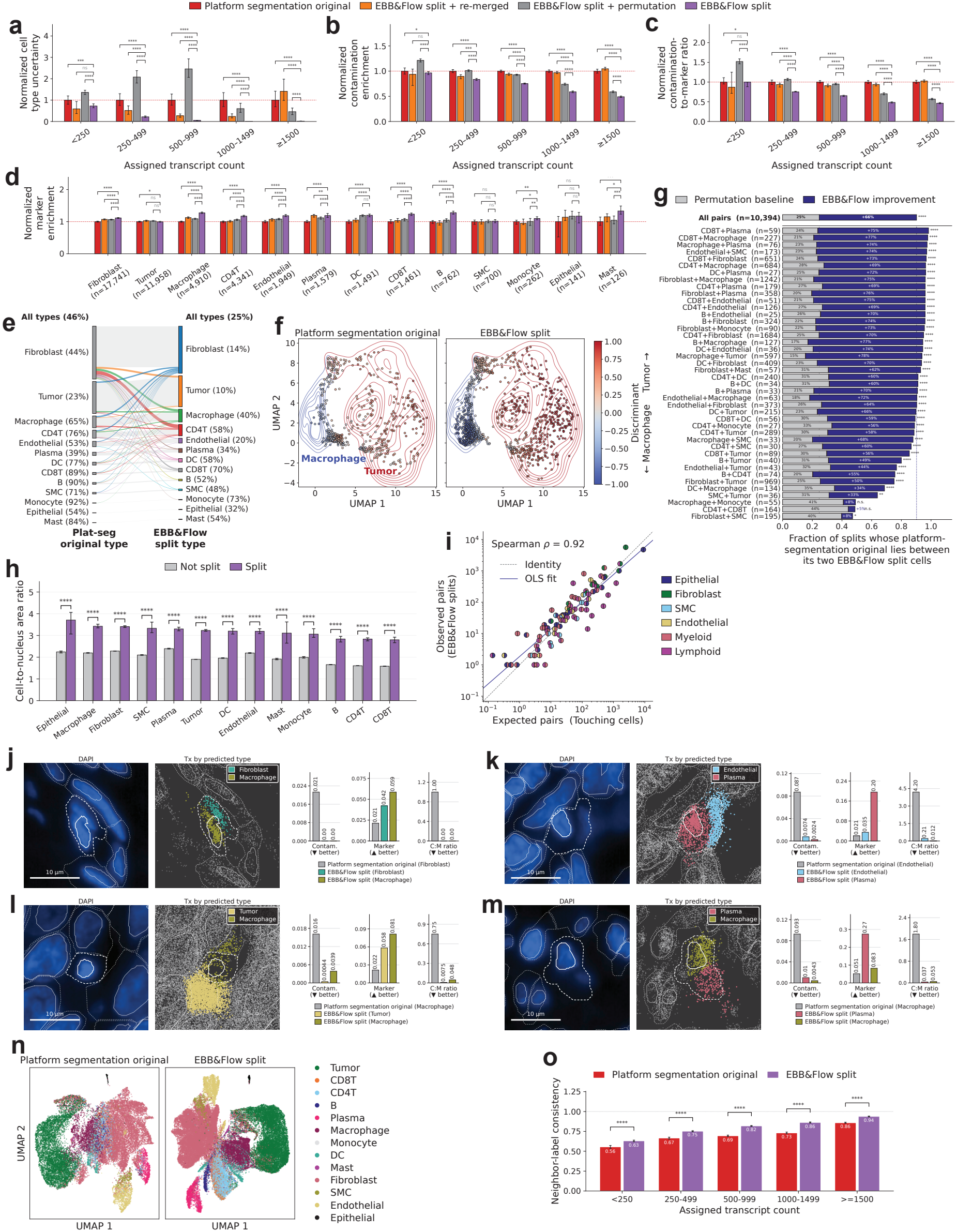
Ebb&Flow resolves undersegmented platform segmentation cells into transcriptionally coherent split cells on a 10x Atera CESC sample. **(a–d)** Quality metrics normalized to median original cell performance. (a–c) Metrics are stratified by number of assigned transcripts and cover cell type uncertainty (a), contamination enrichment (b), and contamination-to-marker ratio (c). (d) Marker enrichment stratified by cell type, *n* denotes number of split cells for each cell type. **(e)** Cell types of platform segmentation original cells (left) and their split cells (right), weighted by number of split cells. Percentages give the fraction of original cells with a split cell of a different type (left) and of split cells derived from an original cell of a different type (right). Gray ribbons depict unchanged types. **(f)** Macrophage–Tumor splits projected into a UMAP of nucleus-anchored Macrophage and Tumor cells (contours). Points are colored by a logistic discriminant between the two types. Left: projection of platform segmentation original cells. Right: projection of Ebb&Flow split cells. **(g)** Fraction of splits whose original lies between its two split cells on the discriminant for that type pair, against a within-split transcript permutation baseline. *n* denotes splits per cell type pair. For each pair, *p*-values denote one-sided paired Wilcoxon tests per pair. For the pooling over all pairs, *p*-values denote an exact Poisson-binomial test pooled over all pairs. Blue denotes improvement over the null. **(h)** Cell-to-nucleus area ratio of split and unsplit platform segmentation cells. **(i)** Observed split pairs of each cell type pair against counts expected from touching platform segmentation cells. Dashed line is the identity. Solid line is the log–log least-squares fit. **(j–m)** Representative splits with DAPI evidence of an unsegmented nucleus. Left: DAPI with platform segmentation nucleus (solid) and cell (dashed) boundaries. Platform segmentation cell chosen to be split is bolded. Middle: transcripts colored by predicted type of the split cell they belong to. Right: per-cell metrics. **(n)** Separately fit UMAPs of platform segmentation original cells and split cells, colored by predicted cell type. **(o)** Fraction of the 15 nearest UMAP neighbors sharing a cell’s predicted type, stratified by transcript count. Bars show means with 95% bootstrap confidence intervals. In **(a–d**,**h)**, bars show medians with 95% bootstrap confidence intervals. In **(a–d**,**h**,**o)** *p*-values denote one-sided Mann–Whitney U tests (* *p <* 0.05, ** *p <* 0.01, *** *p <* 0.001, **** *p <* 10^*−*4^, ns not significant).

### Ebb&Flow reduces contamination and recapitulates matched scRNA-seq signal across platforms

To evaluate whether Ebb&Flow recovers the transcriptional structure of matched single-cell references, we assembled a benchmark of 13 iST datasets, spanning five technologies (10x’s Xenium 5K, 10x’s Atera, Bruker Spatial Biology’s CosMx 6K, Bruker Spatial Biology’s CosMx WTx, and Vizgen’s MERFISH 2.0) and covering six diseases and one healthy tissue. Three cancers, colorectal adenocarcinoma (COAD), hepatocellular carcinoma (HCC), and ovarian cancer (OV), were each profiled on Xenium 5K and CosMx 6K in the SPATCH study ^19^. Cervical cancer (CESC) was profiled on 10x Xenium 5K and 10x Atera and made publicly available by 10x Genomics ^18,20^. Breast cancer (BRCA), clear cell renal cell carcinoma (ccRCC), and healthy pancreas (Pancreas) tissue were profiled on CosMx WTx and made publicly available by Bruker Spatial Biology ^21^. Finally, both BRCA and COAD were profiled on MERFISH 2.0 and made publicly available by Vizgen ^22^. For each tissue, we obtained corresponding single-cell RNA sequencing (scRNA-seq) data. For the Xenium 5K, Atera, and CosMx 6K datasets, these came from matched tissue ^19,23^. For the other datasets, single-cell references were drawn from publicly available atlases ^24,25,26,27^.

We compared Ebb&Flow against Proseg ^12^ (a cellular Potts model), Segger ^13^ (a graph neural network) and the platform segmentation, drawn from morphology stains. To assess each method’s outputs against the matched references, we harmonized cell type labels across the scRNA-seq datasets and trained a logistic regression classifier to predict cell type from gene expression, fitting one classifier per scRNA-seq dataset. For each method and iST dataset, we applied the corresponding classifier to transfer cell type labels to the spatial cells. From each reference we also derived marker genes and contaminating genes, which are defined as marker genes for one cell type that occur at low levels in another (Methods).

We first assessed contamination enrichment, the fraction of transcripts assigned to a cell that are markers of another cell type and low in expression for the target cell type. We averaged contamination within each cell type and then across cell types to give each type equal weight, and normalized to the platform segmentation value (Fig. 2a). Ebb&Flow reduced contamination enrichment relative to the platform segmentation on 12/13 datasets, whereas Proseg exceeded the platform value on 3/13 datasets and Segger on 7/13. Resolving these values by cell type and averaging across datasets showed that the reduction held across all phenotypes (Fig. 2b). The largest gains were in immune cells, including CD8+ T, CD4+ T, NK, plasma, neutrophil, mast, and macrophage cells, and in endothelial cells. Immune cells are often densely packed among other cell types in tumors, which makes them prone to picking up transcripts from their neighbors. Macrophages and endothelial cells also have irregular shapes that are difficult to segment. This consistency set Ebb&Flow apart from Proseg and Segger, which each increased contamination enrichment for some cell types.

We next investigated the contamination-to-marker ratio, that is, the number of contaminating transcripts divided by the number of marker transcripts for the cell’s own type. A method could reduce the contaminating fraction by discarding transcripts wholesale, including the markers that identify each cell, or by diluting cells with extra transcripts. However, the contamination-to-marker ratio falls only when contamination drops faster than marker signal, and so it measures noise relative to signal rather than relative to total counts. On this metric, Ebb&Flow improved on the platform segmentation on every dataset and was the only method to do so (Fig. 2c). Resolved by cell type, Ebb&Flow reduced the contamination-to-marker ratio relative to the platform segmentation for 13 of 15 cell types, by 3–18% (Fig. 2d, right). As in the enrichment analysis, the largest relative reductions were in immune populations, led by macrophages (18%) and CD4+ T cells (16%), followed by dendritic, mast, NK, and CD8+ T cells (13% each). The two exceptions were epithelial and tumor cells, for which Ebb&Flow’s ratio exceeded the platform segmentation’s by 0.1% and 8%, respectively, while no other method reduced it by more than 3% for either type.

We hypothesized that Ebb&Flow was reducing contamination by removing transcript bleed (Supplementary Video 4). We reasoned that if Ebb&Flow reduced contamination mainly by fixing bleed between neighboring cells, the contaminating transcripts it removed should have a likely source close by. We therefore measured the distance from each contaminating transcript’s assigned cell to the nearest cell of the type that normally expresses it. Counting the contaminating transcripts whose source lies within a given distance gives a cumulative bleed curve for each dataset (Fig. 2e). Across every dataset and platform, the Ebb&Flow curves lay below those of all other methods, indicating that it assigned fewer contaminating transcripts at every distance from their likely source. Ebb&Flow also produced the lowest bleed for every cell type, with the largest absolute reductions in endothelial cells, macrophages, and plasma cells (Fig. 2f). On Xenium 5K, Atera and MERFISH 2.0, the contaminating transcripts that Ebb&Flow reassigned usually had a correct-type cell close by (median 8–18 *µ*m), consistent with the reassignment of locally bled transcripts (Supplementary Fig. 4a,b). On the CosMx platforms these distances were generally larger (median 15–41 *µ*m), suggesting that mechanisms beyond local bleed contribute more there.

**Figure 4:**
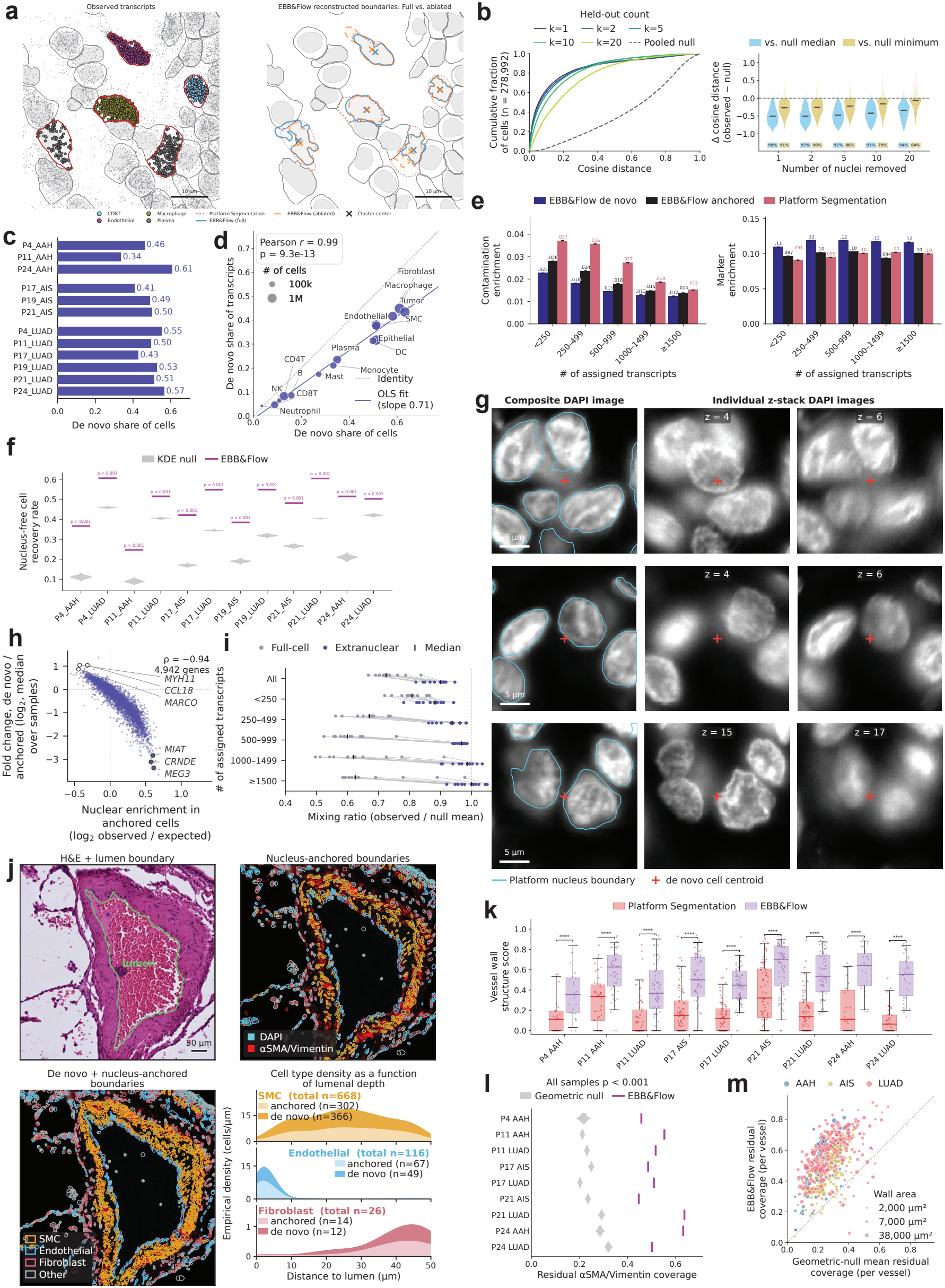
Ebb&Flow recovers de novo cells missed by nucleus-based segmentation (Xenium Prime 5K, 12 lung tissue samples). **(a)** Example nucleus-removal experiment. Left: observed transcripts with the removed cells’ transcripts colored by type. Right: Ebb&Flow boundaries with full run (blue) and with ablated nuclei (orange), alongside platform segmentation (red). **(b)** Recovery of removed cells across all cross-sample pairs. Left: cumulative cosine distance between each removed cell’s full-run profile and its best de novo match after removal, by number of nuclei removed, against a specificity null (dashed). Right: per-cell difference from the null median and minimum. Percentages denote the fraction of cells below zero. *n* denotes the total number of cells evaluated. **(c)** De novo fraction of cells broken down by sample. **(d)** De novo share of transcripts against share of cells for each cell type. Marker area scales with total number of cells. **(e)** Contamination (left) and marker (right) enrichment for Ebb&Flow de novo, Ebb&Flow nucleus-anchored, and platform segmentation cells stratified by transcript count. **(f)** Fraction of platform segmentation nucleus-free cells recovered as Ebb&Flow de novo cells versus a KDE null (Monte Carlo test, 1,000 draws). **(g)** DAPI validation of three de novo cells (rows). Left: 10x composite image with nucleus boundary. Right: individual *z*-plane images. Red cross denotes de novo centroid. **(h)** Per-gene log_2_ fold change (de novo / anchored, median over samples) versus nuclear enrichment in anchored cells (log_2_ observed / expected nuclear transcripts). *ρ* denotes Spearman correlation. **(i)** Ratio of observed to permutation-null mixing of de novo and anchored cells in per-sample UMAPs, using full-cell or extranuclear profiles. **(j)** A blood vessel in sample P17_AIS. Top left: H&E with annotated lumen. Top right: segmentation over DAPI and *α*SMA/vimentin immunofluorescence without de novo boundaries. Bottom left: the same as top right but including de novo boundaries. Bottom right: radial endothelial, SMC and fibroblast density by lumen depth. **(k)** Vessel wall structure score. *p*-values are two-sided Wilcoxon signed-rank test. (* *p <* 0.05, ** *p <* 0.01, *** *p <* 0.001, **** *p <* 10^*−*4^). **(l)** Residual *α*SMA/vimentin coverage recovered by de novo boundaries versus a geometric null (Monte Carlo test, 1,000 draws). **(m)** Per-vessel Ebb&Flow versus geometric-null residual coverage, stratified by stage (color) and wall area (size).

We next investigated whether reduced contamination improved biological interpretation, using two analyses against the matched scRNA-seq references. The first was differential expression (DE) concordance. For every pair of cell types, we performed a differential expression analysis on the spatial data and on the matched scRNA-seq data independently and computed the Spearman correlation between the two resulting differential expression vectors. For each cell type pair, we ranked the methods from best performance (with a score of one) to worst (with a score of zero) (Fig. 2g). On 11/13 datasets, Ebb&Flow significantly outperformed every other method (*p <* 0.05, Wilcoxon signed-rank test), and no method significantly outperformed Ebb&Flow on any dataset. We ranked methods the same way on marker specificity, defined as the fraction of a marker gene’s transcripts assigned to cells of the type that normally express it. Here, Ebb&Flow significantly outperformed all other methods (*p <* 0.01, Wilcoxon signed-rank test) across all datasets (Fig. 2h).

To better understand the driver of Ebb&Flow’s advantage in Fig. 2g,h, we compared each method’s gain over the platform segmentation with the difficulty of each cell type pair or marker. We measured difficulty by the platform segmentation’s own score, which was lower for cell type pairs from the same lineage and for markers less cleanly separated from their nearest competitor in the scRNA-seq reference, as expected (Supplementary Fig. 5e). We then plotted each method’s gain against this score, fitting a LOWESS curve per dataset and averaging across datasets (Fig. 2i). Ebb&Flow improved over the baseline across the full observed difficulty range on both analyses, and for DE concordance it was the only method to do so, with Proseg and Segger at or slightly below parity throughout. These gains were not uniform across difficulty. For marker specificity, Ebb&Flow’s gain followed an inverted U pattern, with its lowest gains on the hardest and easiest instances and its largest on those of intermediate difficulty. Proseg showed the same shape at smaller magnitude. For DE concordance the shape was only partially observable, because the baseline rarely produced concordance below ∼0.3, but within the observed range Ebb&Flow’s gain rose modestly to a peak at intermediate difficulty and declined steadily as instances became easier. Together, these patterns suggest that Ebb&Flow’s advantage is on instances where the baseline’s errors are challenging but correctable, rather than on those that are relatively easy or intrinsically hard to resolve.

Finally, we asked whether Ebb&Flow must be trained on each tissue it is applied to, or whether a trained model transfers across samples. Using 12 lung samples ^9^ profiled on Xenium 5K with a custom 100-gene add-on panel and referenced against the Lung Cancer Atlas (LuCA) ^28^, we trained Ebb&Flow on each source sample and evaluated its contamination-to-marker ratio on every target sample (Fig. 2j). Normalizing each transferred model to the target-trained model on the same target showed that cross-sample transfer changed the ratio by −5% to +10% (Fig. 2j, middle), so a model trained on one lung sample recovered nearly the performance of one trained directly on the target. Transferred models still outperformed the platform segmentation, improving the contamination-to-marker ratio by 17%–33% across all source–target combinations (Fig. 2j, right). Absolute performance varied more across target samples than across source samples (Fig. 2j, left), indicating that the achievable performance is set primarily by the tissue being analyzed rather than by the sample used for training. Across all lung samples, target-trained and cross-trained Ebb&Flow performed similarly on contamination enrichment and the contamination-to-marker ratio, and both outperformed the comparison methods (Supplementary Fig. 5a,b). The two differed on the downstream metrics. The target-trained model had significantly higher marker specificity on 8/12 samples (Supplementary Fig. 5d), whereas the cross-trained model had significantly higher DE concordance on 8/12 samples (Supplementary Fig. 5c). We next asked whether transfer extends across cancer types, repeating the analysis on COAD, HCC, and OV samples profiled on Xenium 5K and CosMx 6K. Transfer across cancer types was costlier than transfer within lung, changing the contamination-to-marker ratio by −5% to +25% relative to the target-trained model (Supplementary Fig. 5f). Together these results show that Ebb&Flow generalizes across samples of the same tissue type without sample-specific training, and that transfer performance is dependent on the similarity of the underlying source and target tissues.

### Ebb&Flow splits incorrectly merged cells into transcriptionally coherent cells

Merged nuclei are a common segmentation failure in densely packed tissue, and the resulting cells confound cell typing analogously to doublets in scRNA-seq. Ebb&Flow can split such cells by creating a de novo cell that takes a substantial fraction of its transcripts from an existing cell, effectively dividing it into two or more pieces. If these splits separate genuinely distinct cells, the pieces should be more coherent than both the original cell and a random division of its transcripts. We tested this by scoring each split cell on several scRNA-seq-derived metrics, stratifying by transcript count and normalizing to the median original cell in each stratum, since transcript count strongly affects expression-based quality metrics. We compared split cells to two controls. Re-merging the split cells (Ebb&Flow split + re-merged) from each original cell isolates the effect of the transcripts Ebb&Flow adds or drops, and shuffling transcripts among split cells while keeping their counts fixed (Ebb&Flow split + permutation) tests whether a random division of the same transcripts would suffice.

On the 10x Atera cervical cancer dataset, Ebb&Flow split cells were more transcriptionally coherent than the original platform segmentation cells, with lower cell type uncertainty, contamination enrichment, and contamination-to-marker ratio in every transcript count stratum and a gap that widened as transcript count increased (Fig. 3a–c). Split cells also showed higher marker-gene enrichment in 11/13 cell types (Fig. 3d). Neither control reproduced these gains. In most strata, re-merged cells improved on the original cells but remained worse than split cells, and in the highest transcript-count stratum their cell type uncertainty exceeded the originals’ (Fig. 3a). The transcripts Ebb&Flow adds and drops therefore account for part, but not all, of the improvement. Permuted cells had higher cell type uncertainty than the original cells below 1000 transcripts, consistent with random pieces of a mixed pool, and split cells outperformed them in every stratum (Fig. 3a–c). For marker enrichment, split cells significantly exceeded permuted cells in 9/13 cell types (Fig. 3d). These results were largely concordant across the remaining 12 benchmark datasets as well as when stratified by cell type (Supplementary Fig. 6a–c, Supplementary Fig. 7). Together, these findings suggest that both the decision to split and the specific partition Ebb&Flow chooses contribute to more transcriptionally coherent cells, and that the cells Ebb&Flow splits are typically mixtures of distinct cells rather than fragments of single ones.

Across all cell types, most split cells retained the type of their original cell (Fig. 3e). Nevertheless, 46% of split original cells produced at least one cell of another type, and 25% of split cells differed in type from the original cell that they were split from. These fractions varied by cell type, ranging from 23% (tumor) to 92% (monocyte) among original cells and from 10% (tumor) to 73% (monocyte) among split cells, with the highest values in rarer immune types. In absolute terms, however, fibroblasts, tumor cells, and macrophages contributed the most splits into other types.

We reasoned that if a split separates two cells of different types, the original cell should look like a mixture of the two types, and each split cell should look like one of them. For each pair of cell types observed in a split, we trained a logistic classifier on Ebb&Flow nucleus-anchored cells of those types from the same tissue and used it to score the original and split cells (Methods). Visualizing this for tumor–macrophage splits, we embedded nucleus-anchored tumor cells and macrophages with UMAP and projected the original and split cells onto the same space. Most original cells fell between the two densities, with classifier scores mostly between −0.5 and 0.5 (Fig. 3f, left). After splitting, they separated into either the tumor or the macrophage density, with most scores beyond ±0.5 (Fig. 3f, right). Across all splits, the original cell scored between its two split cells 91% of the time, compared with 25% under a size-preserving permutation (Fig. 3g). When stratified by cell type pair, this advantage was significant in 40 of 42 pairs (*p <* 0.05, Wilcoxon signed-rank test). The two exceptions, CD4+ T–CD8+ T and macrophage–monocyte, are closely related pairs that the classifier has little basis to separate.

We further reasoned that a cell that absorbs a neighbor whose nucleus was missed should carry more cytoplasm per nucleus than a correctly segmented one, so merged cells should also be detectable from their shape alone. Consistent with this, cells that Ebb&Flow split had larger cell-to-nucleus area ratios in the platform segmentation than cells it left intact (Fig. 3h, Mann–Whitney U, *p <* 10^−4^). This held for all 13 cell types on this dataset and for almost all cell types on the other datasets with cell and nucleus boundaries (Supplementary Fig. 6d).

We next checked whether Ebb&Flow favors splitting particular cell type combinations. For each pair of cell types, we compared the number of splits into that pair with the number of platform cell pairs of those two types whose boundaries lie within 1 *µ*m of each other (Fig. 3i, Methods). The two agreed closely across four orders of magnitude (Spearman *ρ* = 0.92), with the OLS fit tracking the identity line. Lymphoid–lymphoid pairs were the largest outlier to this pattern, with the fewest Ebb&Flow splits per pair of touching original cells. However, lymphocytes are small and round with little cytoplasm extending beyond the nucleus, so adjacent pairs are already separated correctly by the platform segmentation and leave Ebb&Flow little to correct. Splits therefore recapitulate the adjacency structure of the tissue rather than reflecting a bias of the model toward particular type combinations.

Inspecting individual splits against the imaging data, we found recurring cases where the DAPI channel showed a second, unsegmented nucleus in or near the original cell, with the transcripts of one split cell localized around it. The cases spanned common cell type splits in this tissue, such as a fibroblast–macrophage split (Fig. 3j), an endothelial–plasma split (Fig. 3k, Supplementary Video 5), a tumor–macrophage split (Fig. 3l), and a plasma–macrophage split (Fig. 3m). In all these cases, both Ebb&Flow split cells had lower contamination and higher marker enrichment than the original cell.

To see the overall effect of splitting, we embedded the original and split cells separately with UMAP (Fig. 3n). In the original cells, cell types were mixed across much of the embedding, while split cells formed tighter single-type clusters. We quantified this separation as neighbor-label consistency, the fraction of each cell’s 15 nearest UMAP neighbors that share its predicted type (Fig. 3o). Consistency rose with transcript count for both original and split cells, as expected since cells with more transcripts are classified more reliably. Even so, split cells were significantly more consistent than original cells of similar transcript count in every bin, from 63% vs 56% in the lowest to 94% vs 86% in the highest. Across the other 12 benchmark datasets, split cells were significantly more consistent in 50 of 58 transcript-count bins, while original cells were more consistent in only 4 of 58 (Supplementary Fig. 6e).

### De novo cells recovered by Ebb&Flow are validated by orthogonal imaging and resolve vascular wall architecture

Recent work examining thicker slices in 3D spatial proteomics ^29^ has shown that the typical 5 *µ*m slices used in most iST workflows can lead to dropping 30–50% of cells. In a thin tissue section, many cells have their nucleus mostly or entirely out of plane, so DAPI-based segmentation cannot find them. The result is that many iST datasets capture regions that are actually much denser than they appear when limited to confidently called nucleus segmentations. Consequently, a substantial portion of transcripts typically lie in the apparent intercellular region where cells are presumably unable to be detected but likely exist given the transcript density. Further, given that there are computational challenges in nuclei detection and segmentation, the realized dropout rate in iST datasets likely exceeds the 30–50% estimate which was based on perfect capture of nuclei in 2D slices.

Ebb&Flow addresses this through nuclear dropout during training, in which a random subset of nuclei is withheld from the model (Methods). The model thereby learns to flow transcripts toward cell centers that need not coincide with an observed nucleus, giving it the capacity to recover cells de novo. Consistent with the above reasoning, we find that Ebb&Flow de novo cells make up 15–64% of cells on the seven 10x and Vizgen benchmark datasets and 62–76% on the six Bruker Spatial datasets (Supplementary Fig. 8). To assess whether the Ebb&Flow de novo cells captured truly missed cells, rather than simply artifactual clusterings of transcripts, we rigorously examined de novo cells across multiple experiments and modalities.

We interrogated de novo cells in depth using the previously mentioned 12-sample lung adenocarcinoma progression cohort, profiled on Xenium 5K and spanning atypical adenomatous hyperplasia (AAH), adenocarcinoma in situ (AIS), and invasive lung adenocarcinoma (LUAD). To test whether Ebb&Flow recovers plausible missed cells, we ran an ablation experiment on detected nuclei in a set of patches held out from the model during training. We ran the model twice on the same patches, once with all nuclei provided and once with a subset removed, using the full run as a reference for each removed cell. Fig. 4a shows an example in which five nuclei spanning four cell types were removed at once (left). Without these nuclei, Ebb&Flow still formed a cell at each of the five sites (right), with boundaries that approximately matched those from the full run and the platform segmentation. We repeated this experiment on 6,452 patches (100 × 100 *µ*m) from all 12 samples, spanning a range of nuclear densities and removing *k* ∈ {1, 2, 5, 10, 20} nuclei in each experiment. Each patch was evaluated only by models trained on other samples, which rules out memorization and gave 70,523 model–patch experiments and 278,992 test cells in total.

For each removed nucleus, we took the de novo cell within 10 *µ*m that best matched it and measured the cosine distance between its expression profile and that of its counterpart in the full run. We then asked whether each recovered cell resembled its own counterpart more than the cells around it, comparing this distance with the distances to every other nucleus-anchored cell within 40 *µ*m of the patch center. At every value of *k*, recovered cells were much closer to their counterparts than to their neighbors (Fig. 4b, left), and closer than the median neighbor for 94–98% of removed cells (Fig. 4b, right). Even when comparing against the single most similar neighbor in the patch, the recovered cell matched its own counterpart better, in 91% of cases at *k* = 1 and 64% at *k* = 20 (*p <* 10^−200^ for all *k*, one-sided sign test).

We also investigated whether the recovered cell was a better stand-in for the missing cell than any of its existing neighbors. For this, we measured the distance from the removed cell’s full-run profile to each of the same neighbors. At every *k*, the recovered cell was closer to the removed cell than the median neighbor was for 93–98% of removed cells, and closer than the most similar neighbor for 90–93% (Supplementary Fig. 9a). Both comparisons also held for individual combinations of training sample, evaluation sample, and number of nuclei removed, where the typical recovered cell was closer than both the median and the most similar neighbor in nearly every case (Supplementary Fig. 9b–e).

Removing nuclei also left the rest of each patch largely unchanged. We compared the cell assignments of all transcripts in each patch between the full and ablated runs, using the adjusted Rand index, which is 1 when two assignments are identical. Median agreement was 0.98 with one nucleus removed and 0.81 with 20 removed (Supplementary Fig. 10a), compared to the 0.4 agreement between Ebb&Flow and the platform segmentation. Likewise, only 0.04–0.22 gene reassignments per transcript were needed to make the two runs match, compared with 0.75 between Ebb&Flow and the platform segmentation (Supplementary Fig. 10b). Both results also held across individual pairs of training and evaluation samples (Supplementary Fig. 10c,d). Even with all detected nuclei provided, de novo cells were common in the lung samples. In standard inference, where Ebb&Flow is trained and run on the same sample, de novo cells made up 34–61% of cells across samples (Fig. 4c). This share varied widely across cell types (Fig. 4d). For each cell type, the fraction of its cells that were de novo closely tracked the fraction of its transcripts assigned to de novo cells (Pearson *r* = 0.99, *p* = 9.3 × 10^−13^), though every cell type fell below the identity line. De novo cells thus consistently carried fewer transcripts than nucleus-anchored cells of the same type.

Cell types with a larger de novo share also tended to be larger cells. We measured each cell type’s size as the median radius of its platform segmentation cells, where a cell’s radius is the mean distance of its transcripts from their centroid. Across 15 cell types, de novo share was strongly correlated with size (Spearman *ρ* = 0.95, Supplementary Fig. 11c), with tumor cells, fibroblasts, and macrophages large and often de novo, and neutrophils and lymphocytes small and rarely de novo. This correlation was positive in all 25 datasets we examined across five platforms, and significant in 22, including all 16 Xenium 5K datasets (*p <* 0.05, Spearman correlation test, Supplementary Fig. 11a,b).

We next assessed the quality of de novo cells, measuring how pure each cell was for its assigned cell type using contamination enrichment and marker enrichment (Fig. 4e). As both metrics can depend on the number of transcripts assigned to a cell, we stratified all comparisons by transcript count. Controlling for this confounder, de novo cells were purer than both nucleus-anchored Ebb&Flow cells and platform segmentation cells, with lower contamination enrichment and higher marker enrichment than both in every transcript-count bin. Ebb&Flow de novo cells remained consistently purer by these metrics than platform segmentation cells when stratifying by sample (Supplementary Fig. 12) and for most major cell types (Supplementary Fig. 13). The transcript deficit of de novo cells and the link between their prevalence and cell size suggest that many of them are cells physically present in the section whose nuclei were missed by two-dimensional nuclear segmentation. A nucleus may be missed because it lies mostly outside the section, because it sits at a focal depth that contributes little to the composite DAPI image, or because it overlaps another nucleus at a different depth and merges with it in the composite. We tested this hypothesis in three ways.

First, the iST platform provided a natural experiment. For a small subset of cells, the platform’s segmentation draws a cell boundary without identifying a corresponding nucleus in the DAPI signal, which is a situation Ebb&Flow’s de novo cells are designed to handle. We counted one of these nucleus-free platform cells as recovered when a de novo cell centroid fell within its boundary (Fig. 4f). Recovery rates ranged from 25% to 61% across samples. To check that this was not due to chance, we compared against 1,000 random sets of de novo cell locations, drawn to match the overall spatial density of de novo cells (Methods). Actual recovery exceeded the random sets in every sample, by 20%–230% with a median of 75% (*p <* 0.001, Monte Carlo test), indicating that de novo cells preferentially appear where the platform found a cell but no nucleus. Second, we inspected the individual z-planes of the DAPI image at de novo cell locations. In several cases, Ebb&Flow placed a de novo cell where a nucleus was clearly visible in one of the z-planes but had been missed by segmentation of the composite image (Fig. 4g, Supplementary Video 6). In some of these, the missed nucleus lay in a gap between segmented nuclei. In others, it overlapped a segmented nucleus in the composite and only came into focus at a different depth.

Third, because nuclei lying entirely outside the section leave no signal to image, we analyzed the transcriptome of de novo cells. If their nuclei were out of plane, de novo cells should resemble nucleus-anchored cells of the same type except for transcripts retained in the nucleus. In a shared UMAP of de novo and nucleus-anchored cells matched on cell type and transcript count, the two populations overlapped but did not fully mix, with a median of 72% of the mixing expected if labels were assigned at random (Fig. 4i, Supplementary Fig. 14a). The genes most depleted in de novo cells were those most enriched in the nuclei of anchored cells (Spearman *ρ* = −0.94, Fig. 4h), including nuclear-retained long non-coding RNAs such as *MIAT* and *MEG3* ^30,31,32^. Restricting both populations to transcripts outside the segmented nucleus raised mixing to 90% overall and to 93–99% above 250 transcripts (Fig. 4i, Supplementary Fig. 14c), as the missing-nucleus hypothesis predicts.

To see what de novo cells add biologically, we examined blood vessels, where cell types are arranged in predictable layers. Fig. 4j shows a vessel from an adenocarcinoma in situ sample with a thick muscular wall (top left). Nucleus-anchored cells covered only part of the *α*SMA and vimentin signal in this wall (Fig. 4j, top right), and adding de novo cells filled in much of the rest (Fig. 4j, bottom left). Because *α*SMA and vimentin mark smooth muscle and other stromal cells, this suggests that de novo cells capture much of the vessel wall that nucleus-anchored cells miss, and indeed they made up more than half of the smooth muscle cells in this vessel. Although they were formed without a nucleus, de novo cells fell into the same layers as nucleus-anchored cells of their type, with endothelial cells nearest the lumen, followed by smooth muscle cells and then fibroblasts (Fig. 4j, bottom right). Including them roughly doubled the density of each layer, giving a much fuller picture of the vessel wall than nucleus-anchored cells alone.

To see whether this held more broadly, we curated 530 blood vessels across nine lung samples, including arteries, veins, arterioles, and venules. We first scored how well each method recovered the layering of the vessel wall. We divided each lumen boundary into 20 *µ*m arcs and kept those whose transcripts included markers of at least two of the three wall layers in roughly the expected order from the lumen outward (Methods). Within each kept arc, we measured how well each method’s endothelial, smooth muscle, and fibroblast cells were ordered by layer, using the Spearman correlation between each cell’s distance from the lumen and its layer, scaled from 0 to 1. A method’s score for a vessel was its average over these arcs. Ebb&Flow scored higher than the platform segmentation in all nine samples (*p <* 10^−4^, Wilcoxon signed-rank test, Fig. 4k), indicating that its vessel wall cells more consistently fell in the layer expected for their type.

The gain in *α*SMA and vimentin coverage seen in Fig. 4j held across our atlas of vessels. For each vessel wall, we measured how much of the *α*SMA and vimentin signal left uncovered by platform segmentation cells was covered by Ebb&Flow de novo cells (Fig. 4l). This fraction ranged from 45% to 64% across samples. Because de novo cells could cover some of this signal simply by filling empty space, we compared against random placements of the same de novo cell shapes within the uncovered part of each wall. Across 1,000 random placements, none matched Ebb&Flow’s coverage in any sample (*p <* 0.001, Monte Carlo test). For individual vessels, Ebb&Flow’s coverage exceeded the average random placement in nearly every vessel (Fig. 4m), and the few exceptions were mostly small vessels from AIS and LUAD samples. This may be in part due to the fact that in small vessels the gaps between platform cells are narrow enough that random placements cover much of the residual signal by chance. Additionally, small vessels hold few de novo cells, so a small number of cells off the stained region can move a vessel below the null.

## Discussion

We introduced Ebb&Flow, an end-to-end framework for assigning transcripts to cells in imaging-based spatial transcriptomics. Ebb&Flow trains a flow matching model to move each transcript toward the center of the cell that produced it. Its training targets come from transcripts inside detected nuclei, so it needs no manual annotation or external reference. Across 13 datasets from five commercial platforms and seven tissue types, Ebb&Flow was the only method tested that consistently lowered transcript contamination relative to the platform segmentation, and it agreed best with matched scRNA-seq on differential expression and marker specificity. Because Ebb&Flow can place transcripts away from any detected nucleus, it can also recover previously undetected cells. In doing so, it splits incorrectly merged cells into transcriptionally coherent individual cells and recovers cells whose nuclei were out of plane or missed by two-dimensional segmentation. These de novo cells appear where the platform found a cell but no nucleus, often sit on nuclei visible only in individual DAPI *z*-planes, and differ from nucleus-anchored cells of the same type mainly in lacking nuclear-retained transcripts. Across 530 curated vessels, Ebb&Flow placed wall cells in the expected layer order more consistently than the platform segmentation, and its de novo cells covered much of the wall signal that the platform segmentation cells missed.

Ebb&Flow has several limitations. Training and inference both require GPUs, which may be a barrier for labs without access to them. This cost is offset in part by the fact that trained models transfer across samples of the same tissue, so a single model can be used for an entire cohort. More fundamentally, Ebb&Flow depends on reasonable segmentation inputs. Its training targets are derived from detected nuclei and cell boundaries, so poor segmentation of either leads to worse supervision signal. The inputs also bias inference in one direction. Ebb&Flow can split merged cells and recover cells whose nuclei were missed, but every nucleus it receives acts as a target for the flow, and it has no step that merges cells across nuclei. If the iST platform oversegments a nucleus, Ebb&Flow will tend to keep the resulting cells split. Multinucleated cells pose the same problem, since each of their nuclei anchors a separate cell.

Several of these limitations stem from components that can be swapped out. Ebb&Flow is modular, so its architecture, its supervision rule, and the segmentation used to place training transcripts can each be replaced as better options become available. Moreover, the core ideas of Ebb&Flow are applicable to emerging spatial modalities beyond two-dimensional spatial transcriptomics. The most immediate extension is to thick-section three-dimensional iST, where platforms such as Deep-STARmap resolve transcripts throughout tissue blocks that are 60 to 200 *µ*m thick ^33^. There, transcripts and nuclei can be rasterized onto a volumetric grid, and the flow matching model can be adapted to produce three-dimensional velocity fields. This extension has the potential to produce even more accurate results, since a three-dimensional nuclear boundary excludes the cytoplasmic transcripts above and below the nucleus that a two-dimensional outline lets in.

As spatial transcriptomics cohorts grow to millions of cells, assignment errors that follow tissue structure recur across samples, and more data alone cannot correct them. Ebb&Flow shows that the information needed to correct these errors is already present in the measurements. The positions and identities of detected transcripts carry enough signal to trace each one back to its cell of origin, even when its nucleus was never segmented. Recovering this signal yields cleaner expression profiles, restores cells that segmentation missed, and resolves tissue structures such as vessel walls that segmentation-based methods only partly capture. As imaging-based spatial transcriptomics moves toward larger panels, thicker sections, and more samples per study, accurate assignment will let these data reveal the cellular organization of tissue more completely and faithfully than segmentation alone.

## Methods

### Flow matching for empirical Bayes bootstrapping

#### Flow matching

We build upon the flow matching framework for generative modeling ^14,15^. Given a prior probability distribution *p*_0_ that can be easily sampled from and a set of samples from a target distribution *q* (say both are defined over the Euclidean space ℝ^*d*^), flow matching learns a time-dependent velocity field *v*_*θ*_ : ℝ^*d*^ × ℝ ↦ ℝ^*d*^ from which it can generate samples by first sampling *x*_0_ ∼ *p*_0_ and solving the following ordinary differential equation (ODE)

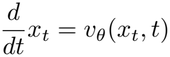

from time *t* = 0 to time *t* = 1. Letting *p*_*t*_ denote the marginal probability distribution of *x*_*t*_, flow matching aims to learn *v*_*θ*_ so that *p*_1_ ≈ *q*. To do this, flow matching minimizes an empirical version of the following loss

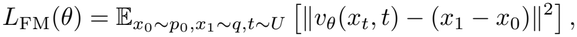

where *x*_*t*_ = (1 − *t*)*x*_0_ + *tx*_1_ and *U* is some distribution over [0, 1]. Given mild regularity conditions on *p*_0_, *q*, and *U* and enough model capacity for *v*_*θ*_, minimizing *L*_FM_ leads to a velocity field *v*_*θ*_ that results in *p*_1_ approximating *q* arbitrarily well ^34^.

The setting considered in this paper differs from the standard flow matching setting in that we are given only samples from the prior distribution in the form of transcript positions and gene information as well as side information in the form of nuclear segmentations and, possibly, cell segmentations. Using this auxiliary information, we construct plausible (*x*_0_, *x*_1_) pairs by bootstrap sampling transcripts within the nuclei (to create *x*_1_) and then perturbing the *x*_1_ to create *x*_0_. Each transcript in *x*_1_ is positioned at the centroid of its nucleus of origin, and these transcripts are perturbed by sampling from a structured perturbation distribution. The *x*_0_ locations are sampled within the platform cell segmentation, with additional perturbation.

Given these (*x*_0_, *x*_1_) pairs, we can apply the flow matching methodology from above and minimize an empirical version of the flow matching loss *L*_FM_. The difference here is that (*x*_0_, *x*_1_) are drawn from a coupled distribution, as opposed to being statistically independent. However, recent work has demonstrated that flow matching is not only valid but can be significantly improved by using tightly coupled prior/data distributions ^34,35,36^.

#### Modeling the velocity field

Our velocity field operates over square image patches of size *W* × *W* (in all our experiments *W* = 120 *µ*m) and operates at an image resolution of size *R* × *R* (in our experiments *R* = 128). The model takes the following as inputs:

- A sequence of *n* transcripts, each parametrized as a tuple of a spatial location *z* ∈ ℝ^2^ and a gene identity *g*.
- A sequence of nuclei, each of which is represented as an ellipse that is parameterized by a center *c* ∈ ℝ^2^ and a matrix *S* ∈ ℝ^2×2^ such that {*x* ∈ ℝ^2^ : (*x* − *c*)^*T*^ (*SS*^*T*^ )^−1^(*x* − *c*) ≤ 1} represents the ellipse of interest. This ellipse is computed as the largest inscribed ellipse within the minimum rotated rectangle of the nuclear segmentation, and *c* is the rectangle’s center; we refer to *c* as the nucleus centroid.

The model’s outputs are a velocity in ℝ^2^ and a noise logit for each transcript in the sequence.

All positions are linearly transformed so that they are zero-centered at the center of the image patch and rescaled so that they lie in [−*l, l*] (in our experiments *l* = 1.2).

The nuclear information is converted to a tensor 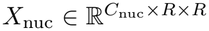 by discretizing the corresponding ellipses and adding a single learnable vector 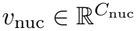 at position (*i, j*) for every nuclear ellipse that has a discretized pixel in that position.

We convert the transcript information to a tensor 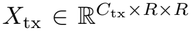 via inverse bilinear interpolation (splatting). Specifically, if we have a transcript corresponding to gene *g* at position (*x, y*) ∈ [−*l, l*]^2^, we compute the pixel coordinates 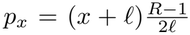 and 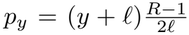, that is, these are the coordinates that arise when we linearly map from the interval [−*l, l*] to the interval [0, *R* − 1]. Letting *i*_*x*,0_ = ⌊*p*_*x*_⌋, *i*_*x*,1_ = *i*_*x*,0_ + 1, *i*_*y*,0_ = ⌊*p*_*y*_⌋, and *i*_*y*,1_ = *i*_*y*,0_ + 1, we compute the bilinear interpolation weights

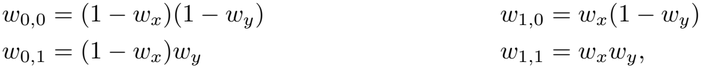

where *w*_*x*_ = *p*_*x*_ − *i*_*x*,0_ and *w*_*y*_ = *p*_*y*_ − *i*_*y*,0_. For a sequence of *n* transcripts with positions (*x*^(*k*)^, *y*^(*k*)^) and genes *g*^(*k*)^, we compute the above values to get 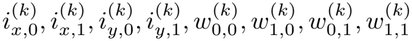 and construct

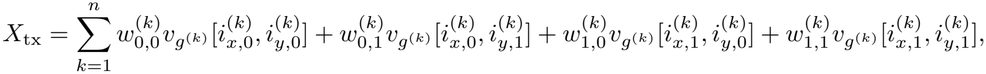

where 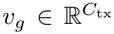 is a per-gene learnable vector and the notation *v*[*i, j*] denotes the *C*_tx_ × *R* × *R* tensor satisfying

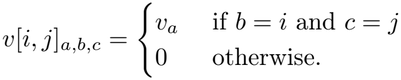

We concatenate *X*_tx_ and *X*_nuc_ along the first dimension to create 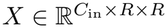, where *C*_in_ = *C*_tx_ + *C*_nuc_. The tensor *X*, along with the time *t* ∈ [0, 1], is then passed into the backbone of the velocity field model, which is an adaptation of the popular UNet architecture for our setting ^17^, specifically a UNet architecture commonly employed in diffusion and flow matching contexts ^16^.

The output of the UNet backbone is another tensor 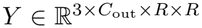. For the *k*-th transcript in the sequence we can then compute

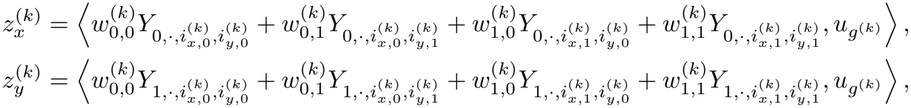

where 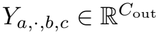 is the vector consisting of values 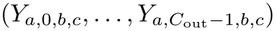 and 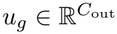 is another per-gene learnable vector. A noise logit 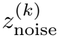 is computed analogously from *Y*_2,·,·,·_. The model’s final output is the sequence of velocities 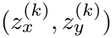 and noise logits 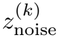.

#### Implementing empirical Bayes bootstrapping

To generate plausible source/target pairs (*x*_0_, *x*_1_) for the transcript assignment problem, we operate on square image patches. Specifically, all the source positions of transcripts (corresponding to *x*_0_, and emulating the observed data) will be within an image patch *P*_inner_ of size *W*_inner_ × *W*_inner_ (*W*_inner_ = 100 *µ*m in this work). To account for the fact that the generating cell of a particular transcript may not be contained in *P*_inner_, the target positions of transcripts (corresponding to *x*_1_, and emulating the goal positioning of the data) will be within a larger patch *P* of size *W* × *W*, which is centered at the same position as *P*_inner_.

Let *c*_1_, …, *c*_*m*_ ∈ ℝ^2^ denote the centroids of nuclei in our dataset that are located in the patch *P* . For each nucleus *k* and gene *g*, let *Z*_*k,g*_ denote the number of transcripts of gene *g* inside nucleus *k*, and let *C*_*k*_ denote the number of transcripts assigned to the cell containing nucleus *k* by the platform segmentation. For each patch we draw *U* uniformly from [3*/*4, 5*/*4] and sample *N* = ⌊*α* min(*U Σ* _*k*_ *C*_*k*_, *N*_max_)⌋ transcripts, where *α* (set to 3*/*2 in this work) accounts for transcripts that will be filtered because their source positions fall outside *P*_inner_, and *N*_max_ = 32,768. Each transcript is independently assigned to nucleus *k* with probability 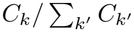, and its gene is drawn from 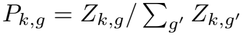. Each sampled gene is then paired with the coordinates *c*_*k*_ to create the target transcript. In summary, the target transcripts are created by sampling from the distribution induced by the genes counted as falling inside the nucleus and then locating that transcript at the centroid of its nucleus of origin.

In all our experiments, the platform provides a cellular segmentation for each nucleus. Our source positions sample from a perturbed distribution over these segmentations. To do this, we create a triangulation *T*_1_, …, *T*_*r*_ of the polygon that corresponds to the cellular segmentation. Each triangle *T*_*i*_ has a corresponding area *A*_*i*_. We normalize each of these areas to get a distribution *Q*_*i*_ = *A*_*i*_*/ Σ* _*j*_ *A*_*j*_. We then perturb this distribution to get a new distribution 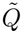 sampled from a Dirichlet distribution with scale parameter *βQ* (*β* = 25 in this work). Then for each transcript we sample a triangle index *j* from 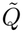 and a location *z*^′^ uniformly from *T*_*j*_. The final source position of this transcript is then given by

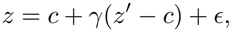

where *γ* is drawn once per nucleus uniformly from the interval [1, 3*/*2] and *ϵ* is drawn from a normal centered at 0 with standard deviation 0.1 *µ*m.

To emulate cross-cell contamination, a fraction of transcripts are displaced into neighboring cells. For each nucleus *k* we draw *s*_*k*_ uniformly from [0, 0.2] and each of its transcripts is displaced with probability *s*_*k*_. The source position of a displaced transcript is generated as above, but from a nucleus *k*^′^ chosen uniformly among those whose centroids lie within 15 *µ*m of *c*_*k*_, while its target position remains *c*_*k*_. Nuclei with no neighbor within 15 *µ*m keep all their transcripts.

We also corrupt a random fraction of transcripts by adding larger amounts of noise. Specifically, a probability *p* is drawn uniformly at random from the interval [0, *f* ] (*f* = 0.15 in this work), and each transcript is then selected with probability *p* to be corrupted. If a transcript is corrupted then its source position is given by

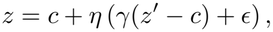

where *η* is drawn uniformly at random from the interval [1, 3].

All transcripts whose source positions fall outside of the patch *P*_inner_ are filtered out. For computational reasons, we place an upper limit (set at 32,768 in this work) on the number of transcripts in each patch. We randomly filter out transcripts until we are at or below this number.

A random fraction of transcripts in each patch are replaced with noise transcripts that do not originate from any cell. A probability *p*^′^ is drawn uniformly from [0, 0.2], and each transcript is replaced with probability *p*^′^. The location of a noise transcript is drawn uniformly either over *P*_inner_ or over the portion of *P*_inner_ not covered by any cell segmentation, the latter with probability *r/*(1 + *r*), where *r* is drawn uniformly from [3, 10] per patch. Its gene is drawn from a mixture of the uniform distribution over the gene panel (with mixing weight drawn uniformly from [0.1, 0.8]) and the pooled nuclear gene distribution of the patch. Noise transcripts have identical source and target positions and are labeled as noise.

To expose the model to transcripts whose nucleus of origin is not observed, each nucleus is removed from the model’s input with probability *q*, where *q* is drawn uniformly from [0, 0.2] per patch (nuclear dropout). The target position of its transcripts (the nucleus centroid) is unchanged.

Patch centers are sampled uniformly within the tissue, and patches with fewer than five nuclei inside *P*_inner_ are rejected.

#### Training the flow matching model

The model was trained to minimize *L*_FM_, computed in units of *µ*m^2^, plus a binary cross-entropy loss between the noise logit and the noise label, with equal weights. Models were trained for 350 epochs of 10^5^ patches each. The flow matching models were implemented in PyTorch and fit using the AdamW optimizer with beta parameters of (0.9, 0.999), learning rate of 0.0001, weight decay of 0.01, and gradient norm clipped to 10. Additionally, we used an exponential moving average with decay rate 0.999 after a warm-up of 100 epochs and an effective batch size of 256. The time value *t* in *L*_FM_ was sampled from a Beta(1,2) distribution.

#### Inference with the flow matching model

Inference is performed by applying the flow matching model to a sliding window of *W*_inner_ × *W*_inner_ patches overlapping by 20 *µ*m, with transcripts taken from the inner patch and nuclei from the entire *W* × *W* patch. Patches containing no nuclei are skipped and their transcripts are left unassigned. For each patch considered, if the number of transcripts exceeds 32,768, we randomly permute the transcripts and perform inference on the same patch in batches of 32,768, processing a portion of the transcripts twice, if necessary.

We use the torchdiffeq package ^37^ to solve the flow matching ODE on batches *B* inputs (*B* = 64 in this work). We use the 5th-order Dormand-Prince solver ^38^, an adaptive ODE solver method, with absolute and relative tolerances set at 10^−5^. The result of solving the flow matching ODE is a *t* = 1 spatial position for every transcript in the batch.

Due to overlapping windows and potential resampling, some transcripts may appear in multiple batches and thus will have multiple *t* = 1 spatial positions. In these cases, we keep the final coordinates from the patch whose center is closest to the transcript’s observed position. Ties, which arise when a transcript is processed twice within the same patch, are resolved in favor of the first subset in which it was processed.

#### Clustering and assigning transcripts

Transcripts whose predicted noise probability at their *t* = 1 position exceeds 0.5 are left unassigned. We cluster the remaining transcripts using single linkage clustering. Specifically, two transcripts with inferred positions *x, x*^′^ ∈ ℝ^2^ are connected if their Euclidean distance satisfies ∥*x* − *x*^′^∥_2_ ≤ *τ* (*τ* = 1.5 *µ*m in this work) and clusters are the connected components of the resulting graph. The spatial position of a cluster is given by the average of its associated transcripts.

Each cluster is matched to the nucleus with the nearest centroid. Clusters that lie inside that nucleus’s ellipse and within 2 *µ*m of its centroid are merged to form the cell anchored on that nucleus. We call these cells nucleus-anchored cells.

#### De novo cells

For clusters not assigned to a nucleus, we keep those containing at least 50 transcripts and designate them as de novo cells, while the remainder are dropped.

To draw a cell boundary for a de novo cell, we used the initial positions of its assigned transcripts. We binned the transcripts on a square grid spanning their bounding box padded by 8% (128 bins per side for fewer than 200 transcripts and 256 otherwise) and smoothed the histogram with an isotropic Gaussian of bandwidth *h* = 0.1(*σ*_*x*_ + *σ*_*y*_), where *σ*_*x*_ and *σ*_*y*_ are the coordinate standard deviations. The boundary is then the longest contour at 15% of the smoothed maximum, smoothed by a periodic cubic spline (smoothing factor 3, 200 points). The convex hull was used whenever this procedure failed.

### Benchmark design

We compared Ebb&Flow with the segmentation supplied by each platform and with two transcript-based methods, Proseg ^12^ and Segger ^13^, on 25 datasets from five imaging platforms (Supplementary Table 1). None of these datasets has ground-truth transcript assignments, so every metric is defined relative to a single-cell RNA-seq reference from the same tissue.

For each dataset we built one reference object. It defines, for every cell type, a set of marker genes, a set of contaminating genes and a pseudobulk expression profile, and it carries a classifier that assigns cell types to spatial cells. Every method on a dataset was scored against this single reference, on one fixed gene panel, with cells typed by the same classifier. Reference construction and all metrics are implemented in the `scref` package [https://github.com/tansey-lab/scref].

#### Transcripts and nuclei

We kept only transcripts from gene-targeting probes. Negative-control and blank codewords were removed using the platform’s is_gene flag (Xenium, Atera), the SystemControl and Negative probe prefixes (CosMx) or the Blank- prefix (MERFISH 2.0). CosMx coordinates were converted from pixels to micrometers at 0.12028 *µ*m per pixel.

For Xenium and Atera we used the platform’s nucleus and cell boundary segmentation polygons. For CosMx we used the transcript assignments to construct the nucleus and cell boundary polygons. Specifically, each nucleus is the convex hull of the cell’s transcripts assigned to the nuclear compartment, and each cell is the convex hull of all its assigned transcripts. CosMx nuclei smaller than 2 *µ*m^2^ or with at least half their area inside a neighboring cell’s polygon were discarded.

MERFISH 2.0 outputs provide cell boundary polygons but no nucleus segmentation. We therefore used the cell boundary from z-plane 3 and approximated each nucleus by that polygon scaled by 0.5 about its centroid.

#### Methods compared

Platform segmentation denotes the platform’s own transcript-to-cell assignment, restricted to cells containing a retained nucleus. Proseg was run with default parameters in its platform-specific input mode. Segger was run with default parameters (`segger segment`), except on MERFISH 2.0 data which required us to use cell-level prediction. Segger did not complete on the CosMx WTx BRCA dataset because of memory limits, so it has no results there.

For all methods, only cells with a nucleus segmentation were included in the analysis for the benchmarks. In particular, Ebb&Flow de novo cells were excluded from the benchmark comparisons.

#### CosMx field-of-view margin

CosMx slides are imaged as a mosaic of fields of view (FOVs), and transcript assignment is unreliable near FOV edges. On CosMx datasets we excluded cells positioned within 50 *µ*m of the edge of their FOV. The margin was fixed before analysis and applied identically to every method and metric. For bleed, the margin restricts which cells are measured as sinks, but every cell remains eligible as a nearest source.

#### Single-cell references

Reference labels were mapped onto a shared coarse vocabulary: B, plasma, CD4+ T, CD8+ T, NK, monocyte, macrophage, neutrophil, mast, dendritic, fibroblast, smooth muscle and pericyte (SMC), endothelial, normal epithelial and tumor cells. The Pancreas reference is the exception; its authors’ coarse annotation was used as is. Cells with unresolvable labels were dropped (listed per reference below).

Proliferating T cells and unlabeled cells were removed from every reference, because a shared cell-cycle signature dominated classifier features. Cell types with fewer than 50 cells in a reference were also removed from that reference and excluded from all analyses. All references used raw UMI counts. For atlases distributed in CELLxGENE format, counts were taken from the raw matrix and Ensembl identifiers were converted to HGNC symbols. Genes without a symbol, and all copies of symbols mapping to several identifiers, were removed.

Large atlases were subsampled to at most 8,000 cells per type. Where an atlas pooled several sequencing platforms or 10x chemistries, each type’s cells were drawn as evenly as possible across them, with any shortfall in one stratum reallocated to the others. This kept per-type sequencing depth from tracking platform composition.

- *Lung*. We used the extended LuCA atlas ^28^. Cell types without a counterpart in the vocabulary were dropped, including mesothelial cells, LUSC, unassigned NSCLC tumor cells, and dividing myeloid cells. Smart-seq2 cells were removed, since they carry read counts rather than UMIs. The remaining cells were subsampled stratified by platform. All 12 spatial lung samples shared one panel and therefore one reference.
- *COAD, HCC and OV (Xenium 5K and CosMx 6K)*. Each tissue’s matched SPATCH scRNA-seq ^19^ served as the reference for both its Xenium 5K and CosMx 6K datasets, with the authors’ major annotations mapped onto the vocabulary.
- *CESC (Xenium 5K and Atera)*. The matched 10x Genomics Flex single-cell dataset ^23^ served as the reference for both the Xenium 5K and Atera datasets. Cell types were inferred by CellConsensus ^39^ and mapped onto the vocabulary.
- *BRCA (CosMx WTx and MERFISH 2*.*0)*. We used an integrated breast cancer atlas from CELLxGENE ^24^, keeping only primary-data cells to remove entries duplicated across constituent studies. Exhausted T, naive T and cycling stromal cells were dropped. Cell subsampling was stratified across five 10x chemistries.
- *ccRCC*. We used a clear cell renal cell carcinoma atlas ^26^, restricted to tumor tissue. Labels were mapped from the authors’ 31 clusters. CA9+ malignant cells were labeled tumor, and PAX8+ renal epithelium was labeled as normal epithelial. Ambiguous, doublet, dead-cell clusters, and megakaryocytes were dropped.
- *COAD (MERFISH 2*.*0)*. We used a colorectal cancer atlas ^25^, mapping from the authors’ intermediate clusters, which separate malignant from normal epithelium. Clusters of cycling T cells were relabeled as proliferating T cells and removed. *γδ* T cells, PLZF+ T cells, innate lymphoid cells, and Schwann cells were dropped. Tumor and adjacent normal samples were both kept. Subsampling was stratified across two 10x chemistries.
- *Pancreas*. We used the adult snRNA-seq data from the ESPACE pancreas atlas ^27^. Cell type labels were mapped from the authors’ level-3 annotation onto a pancreas-specific coarse vocabulary (acinar, ductal, endocrine, etc.). Stellate cells were merged into fibroblasts, and pericytes were merged into SMC. Unsubtyped and cycling immune cells were dropped.

#### Scoring panel

For each dataset, the scoring panel is the intersection of the platform’s gene-targeting probes with the reference genes, minus probes that failed quality control. The only probe that failed quality control was the custom CCL5 probe, which over-reported in every lung sample. It was the most abundant gene in nearly every sample, accounting for 1–10% of all transcripts and up to 84 times the panel’s 99th-percentile gene count. CCL5 was therefore removed from all lung samples.

All single-cell reference objects used to score the methods were built on the corresponding scoring panel. Panel genes absent from a method’s output, such as genes to which Segger assigned no transcripts, were filled with zeros, so per-cell totals are comparable across methods. Throughout, “log-normalized” means counts scaled to 10^4^ per cell over the panel and transformed via log(1 + *x*).

#### Cell-type classifier

For each reference, we fit a multinomial logistic regression with an L2 penalty to predict cell type from expression (scikit-learn LogisticRegressionCV; lbfgs solver; up to 1,000 iterations; penalty strength chosen by threefold cross-validation; random state 0). Input features were log-normalized gene expression values scaled to unit variance without centering. Cell types with fewer than 50 reference cells were dropped.

The training set was augmented by count thinning. For each reference cell, we created an additional pseudocell (with the same cell type label) by downsampling its expression to a target transcript count *d*, drawn uniformly and independently from {50, 75, 100, 150}. Cells with at most *d* panel transcripts were copied unchanged. This augmentation affected only the classifier. All other objects depending on the reference used only the original cells.

#### Marker genes

Marker genes *M*_*t*_ of cell type *t* were found by one-vs-rest Wilcoxon rank-sum tests on log-normalized reference expression (scanpy `rank_genes_groups`). We filtered down to genes with log_2_ fold change above 2, Benjamini–Hochberg-adjusted *p*-value below 0.01, and a test statistic above the median statistic for that type. Of the genes that passed, we kept the 50 with the largest test statistic, or all of them if fewer than 50 passed.

#### Contaminating genes

For each cell type *t*, the contaminating genes *W*_*t*_ are genes that mark other cell types but are rarely expressed in *t*. The candidates were the markers of all other types, excluding the markers of *t* itself. We filtered these down to genes detected in fewer than 25% of type-*t* reference cells and for which some type they mark has a mean log-normalized expression exceeding that of *t* by more than ln 4.

#### Pseudobulk

For each type *t* with reference cells *C*_*t*_, we stored the mean log-normalized expression *µ*_*tg*_ and the detection fraction *f*_*tg*_ of every panel gene *g*:

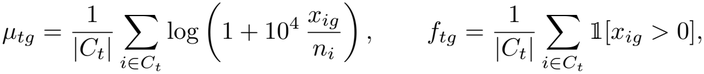

where *x*_*ig*_ is the count of gene *g* in cell *i* and *n*_*i*_ the cell’s total panel count.

#### Contamination enrichment and contamination-to-marker ratio

Let *x*_*ig*_ be the count of panel gene *g* assigned to spatial cell *i, n*_*i*_ its total panel count, and *t*(*i*) its predicted type. The contamination enrichment of a cell is the fraction of its transcripts that are contaminating genes for its type, and its contamination-to-marker ratio divides the same numerator by its own-marker count:

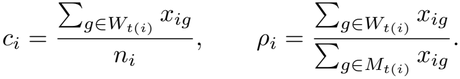

For a given type *t*, let *S*_*t*_ be the spatial cells of type *t*, 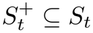 those with *n*_*i*_ *>* 0, and 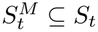 those with at least one marker transcript. Then the contamination enrichment and contamination-to-marker ratio values for type *t* are given by

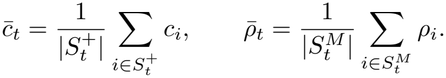

Note that we only compute 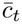 when |*S*_*t*_| ≥ 50 and 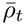 when 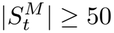, i.e. there are enough cells with the appropriate genes to compute these as accurate means.

Write 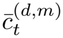 for the contamination enrichment of type *t* in dataset *d* under method *m*. At the dataset level, contamination enrichment is computed as

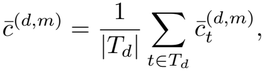

where *T*_*d*_ is the set of cell types in dataset *d*. At the cell-type level, contamination enrichment is computed as

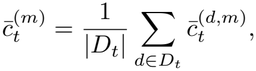

where *D*_*t*_ is the set of datasets in which every method has a value for type *t*.

The contamination-to-marker ratio is summarized identically, with 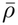 in place of 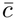.

#### Marker specificity

For each type *t* and marker *g* in *M*_*t*_, we computed the fraction of *g*’s transcripts, summed over all scored cells, that lie in cells typed *t*:

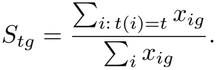

Markers with fewer than 50 transcripts across scored cells were excluded. Transcripts a method leaves unassigned, or that fall in cells removed by the CosMx margin, enter neither the numerator nor denominator.

#### DE concordance

For each method, pseudobulks were computed on the spatial cells exactly as for the reference over the same scoring panel. For each unordered pair of types (*a, b*) with at least 50 cells of each type in the spatial data, we kept genes with nonzero counts in at least 5% of reference cells of *a* or of *b*. Pairs with fewer than 10 such genes were skipped.

Let *µ*_*tg*_ and *f*_*tg*_ be the reference pseudobulk, 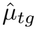 the spatial pseudobulk, and *G*_*ab*_ the kept genes. Then we computed

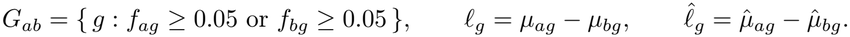

Then for pair (*a, b*), the DE concordance is given by

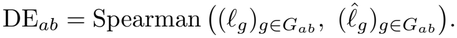

#### Ranking metrics and statistical analysis

The unit of DE concordance is a cell-type pair (*a, b*), and the unit of marker specificity is a type–marker pair (*t, g*). For dataset *d*, let *U*_*d*_ be the units on which every compared method has a value, and let *K*_*d*_ be the number of compared methods. On each unit *u* ∈ *U*_*d*_ we ranked the methods by their metric value, with 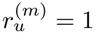 for the best method and tied methods given their average rank, and converted ranks to scores

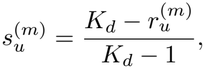

so that the best method scores 1 and the worst 0. The ranking of method *m* on dataset *d* is the mean score 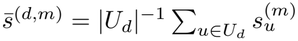, with a 95% percentile bootstrap confidence interval from 2,000 resamples of *U*_*d*_ .

Statistical tests were run on the raw metric values rather than on the scores. For each dataset and each other method *m*, we compared Ebb&Flow with *m* by a one-sided paired Wilcoxon signed-rank test over the units on which both have a value (alternative: Ebb&Flow higher), discarding units with zero difference and requiring at least five paired units. Significance in the opposite direction (Ebb&Flow lower) is reported when the one-sided *p*-value exceeds 0.95. We did not adjust *p*-values for multiple comparisons.

#### Bleed

Bleed measures how many transcripts that mark a nearby cell of another type are assigned to a cell, as a function of the distance to that neighbor. For a cell *i* of type *t* and a source type *s* ≠ *t*, these transcripts come from the eligible genes *E*_*st*_ = *M*_*s*_ ∩ *W*_*t*_, i.e., markers of *s* that are contaminating genes for *t*.

Let 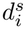 be the distance from cell *i* to the nearest cell of type *s*, measured between nucleus ellipse centers. Let 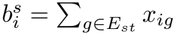 be the number of eligible transcripts in cell *i*. Then the cumulative bleed of type *t* at radius *r* is computed as

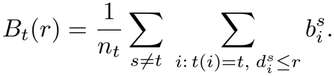

That is, *B*_*t*_(*r*) is the sum of 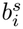 over every source type *s* and over every type-*t* cell within *r* of a type-*s* cell, normalized by the number *n*_*t*_ of measured type-*t* cells. The pooled curves sum the numerators over all types *t* and divide by the total number of measured cells. Per-cell-type bleed at 20 *µ*m is averaged over datasets in the same way as the contamination metrics.

### Split cell analysis

#### Defining splits

We defined splits at the transcript level by comparing each platform segmentation cell, which we call the original cell, with the Ebb&Flow cells that receive its transcripts. Transcripts that Ebb&Flow labeled as noise were excluded throughout. For an original cell *o* and an Ebb&Flow cell *e*, let *n*_*oe*_ be the number of transcripts assigned to *o* by the platform segmentation and to *e* by Ebb&Flow, and let *n*_*o*_ be the total number of transcripts assigned to *o* by the platform segmentation. We call *e* a split cell of *o* if (i) *e* is a de novo cell or the Ebb&Flow cell anchored on *o*’s own nucleus, (ii) *n*_*oe*_*/n*_*o*_ ≥ 0.3, and (iii) *e* has at least 50 transcripts in total. An original cell is split if it has at least 50 transcripts and at least two split cells, so each split original yields two or three split cells.

Criterion (i) excludes Ebb&Flow cells anchored on a different nucleus. Moving transcripts from *o* to a neighboring nucleus-anchored cell is reassignment rather than splitting, since it creates no new cell. An original cell can still be split when its own anchored cell fails criteria (ii) or (iii), provided at least two de novo cells pass them. Each split cell’s transcript count in (iii) includes transcripts it drew from outside *o*, so the split cells of one original need not partition *o*’s transcripts exactly. Conversely, a de novo cell can be a split cell of two original cells, in which case it is counted in both splits.

#### Control cells

We compared each split cell against two controls built from the same split. Let original cell *o* have split cells *e*_1_, …, *e*_*K*_ (*K* = 2 or 3), and let *x*_*k*_ be the expression vector of *e*_*k*_ over the panel genes, with transcript count *n*_*k*_ = Σ_*g*_ *x*_*kg*_. The re-merged cell sums the split cells into a single cell:

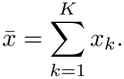

It differs from the original cell only through transcripts that Ebb&Flow recruited from outside the original cell or removed from it.

For the permuted cells, let *T* be the pooled multiset of the *N* = *n*_1_ + · · · + *n*_*K*_ transcripts of the split cells, each labeled by its gene. A permutation draws a partition of *T* into groups *T*_1_, …, *T*_*K*_ with |*T*_*k*_| = *n*_*k*_, uniformly at random among all such partitions, and sets 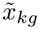 to the number of gene-*g* transcripts in *T*_*k*_. By construction

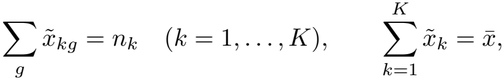

so the permuted cells match the split cells in transcript pool and per-cell transcript count, and differ only in which transcripts are grouped together.

We drew 100 permutations per split. Every metric below was computed on each draw, with each permuted cell retyped by the classifier on that draw, and averaged per cell across draws.

#### Per-cell quality metrics

Original, split, re-merged and permuted cells were restricted to the scoring panel and typed with the dataset’s cell-type classifier, exactly as in the benchmark section. For each cell *i* we computed four metrics. Cell type uncertainty is the Shannon entropy of the classifier’s predicted type probabilities:

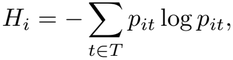

where *p*_*it*_ is the probability the classifier assigns to cell *i* being of type *t*, and *T* is the set of reference cell types. Contamination enrichment *c*_*i*_ and contamination-to-marker ratio *ρ*_*i*_ are the per-cell quantities defined in the benchmark design. Marker enrichment is the fraction of the cell’s transcripts that are markers of its predicted type:

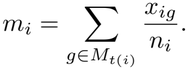

For all of these metrics, we averaged over all cells that fell within the strata displayed in the figure (either by number of assigned transcripts or by cell type). A bin or cell type was dropped when its original cells numbered fewer than 30, and a cell category was dropped from a bin or cell type with fewer than 30 cells of that category.

#### Cell type changes

Each original cell and each split cell was assigned the classifier’s most probable type. We report the fraction of split original cells with at least one split cell of a different type, and the fraction of split cells whose type differs from that of their original cell.

#### Pairwise discriminant analysis

To test whether a split separates two distinct cells, we placed each original cell and its split cells on a one-dimensional axis between the two split cell types. Axes were fit on Ebb&Flow nucleus-anchored cells, which serve as typed examples of each cell type in the same tissue and platform. Anchored cells were log-normalized, and a 30-component PCA (randomized SVD) was fit on a random subset of at most 40,000 anchored cells of all types. For each pair of types *s* and *t*, we fit a class-balanced logistic regression on the PCA coordinates of anchored cells predicted as *s* or *t*, using at most 20,000 cells of each. The decision function was oriented so that *s* is negative and *t* positive, then standardized by its mean and standard deviation over all anchored cells of types *s* and *t*. Original, split and permuted cells were scored through the same log-normalization, PCA projection and standardization.

For a type pair (*s, t*), let *S*_*st*_ be the set of splits whose split cells include both types *s* and *t* and no other type, and let 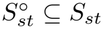 be the splits in *S*_*st*_ with exactly two split cells. We analyzed the pair if |*S*_*st*_| ≥ 15, 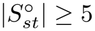, and the dataset had at least 50 anchored cells of each type. The bracketing test used the splits in 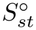. A split brackets its original cell if the *s* split cell scores below the original cell and the *t* split cell scores above it. For the null, we drew 50 size-preserving permutations per split. The null bracketing rate of a split is the fraction of permutations in which the original cell’s score lies strictly between the two permuted cells’ scores, in either order.

For the illustrative embedding of one pair, we fit a separate 30-component PCA and a UMAP (15 neighbors, minimum distance 0.3) on log-normalized anchored cells of the two types (at most 40,000 cells). Original and split cells of that pair were projected into this embedding with the fitted transforms. Their discriminant scores were mapped to [−1, 1] as tanh(*d/σ*), where *d* is the decision function of a logistic regression fit on the anchored cells in this PCA space and *σ* is its standard deviation over the projected original and split cells.

#### Cell-to-nucleus area ratio

For every platform segmentation cell we divided the area of its cell boundary polygon by the area of its nucleus polygon, both taken from the platform segmentation. Cells were grouped by whether Ebb&Flow split them and by their predicted type. Cell types with fewer than 50 cells in either group were excluded. This analysis was restricted to datasets that supply both cell and nucleus boundary polygons.

#### Split pair frequency

We compared the cell type pairs produced by splits with the type pairs of physically touching cells in the platform segmentation. Two platform segmentation cells were called touching if the boundary-to-boundary distance between their cell polygons was below 1 *µ*m. Touching cells were typed with the classifier on their platform segmentation transcripts, so this baseline does not depend on Ebb&Flow. Every unordered pair of split cells from the same original cell formed one split pair, so a split with three split cells contributes three pairs.

For each unordered type pair (*s, t*), including same-type pairs, the expected number of split pairs is the total number of split pairs multiplied by the fraction of touching pairs whose types are {*s, t*}.

#### Embeddings and neighbor-label consistency

We embedded the split original cells and the split cells separately. A split cell shared by two original cells was included once. Each population was log-normalized on the full platform panel, scaled to unit variance (clipped at 10), and reduced to 50 principal components. UMAP was applied with 15 nearest neighbors and minimum distance 0.5. Cells were colored by their predicted type. Because the two UMAPs are fit independently, they do not share coordinates.

Neighbor-label consistency is the fraction of a cell’s 15 nearest neighbors in its own population’s UMAP (Euclidean distance, excluding the cell itself) that share its predicted type.

#### Representative examples

For individual splits we cropped the DAPI image around the original cell and overlaid the platform segmentation nucleus and cell boundaries. Transcripts of the split were colored by the predicted type of the split cell they were assigned to. Per-cell contamination enrichment, marker enrichment and contamination-to-marker ratio were computed exactly as above.

### Nuclear ablation experiments

#### Experimental design

Ablation experiments were performed cross-sample on the 12 Xenium 5K lung samples. For every ordered pair of distinct lung samples (132 pairs), the model trained on one sample (the source) was applied to data from the other (the target).

Experiments were set up once per target sample and shared across all source models. A platform segmentation cell was eligible to be removed if it had a nucleus and at least 30 transcripts and was predicted, by the dataset’s classifier applied to its platform counts, as one of the sample’s five most abundant cell types. The local nuclear density of a cell is the number of other nucleus centroids within 30 *µ*m of its centroid, and eligible cells were split into within-sample density tertiles (low, medium, high). For each tertile and each *k* ∈ {1, 2, 5, 10, 20}, we sampled up to 50 anchor cells. For each anchor we drew *k* distinct eligible cells uniformly without replacement from those whose nucleus centroids lie within 20 *µ*m of the anchor’s. Anchors with fewer than *k* such cells were skipped.

Each experiment used a single *W*_inner_ × *W*_inner_ patch centered on the anchor’s nucleus centroid, with transcripts subsampled to the per-patch limit under a fixed seed when necessary. The model was run twice on identical transcripts, once with all nuclei in the patch (the full run) and once with the *k* selected nuclei removed from its input (the ablated run). The two runs were processed in the same batch, so they differed only in the nuclei supplied.

Each run was clustered as in standard inference, except that clusters with fewer than 3 transcripts were discarded and no 50-transcript floor was applied. A cluster was anchored if its centroid lay within 2 *µ*m of the centroid of a nucleus supplied to that run, and de novo otherwise.

#### Recovery of removed cells

For a removed cell *i*, let *x*_*i*_ be the gene-count vector of the full-run cluster anchored on its nucleus. Removed cells with no anchored full-run cluster were excluded. Let *C*_*i*_ denote the ablated-run de novo clusters whose centroids lie within 10 *µ*m of cell *i*’s nucleus centroid. Writing *x*_*j*_ for the gene-count vector of cluster *j*, the recovered cell 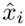 satisfies

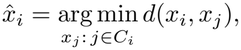

where

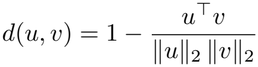

denotes cosine distance. Each removed cell was matched independently. If *C*_*i*_ is empty, then the nearest cosine distance is recorded as 1, and the cell counts as a recovery failure.

We consider a comparison pool *A*_*i*_ that contains every other anchored full-run cluster whose centroid lies within 40 *µ*m of the patch center. We used two nulls:

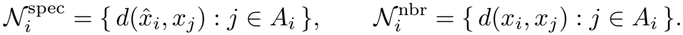

The specificity null 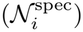 asks whether the recovered cell matches its own target better than it matches other cells. The neighboring-cell null 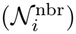 asks whether the recovered cell reconstructs the removed cell better than any existing neighbor would. The specificity null is undefined when *C*_*i*_ is empty. Removed cells with |*A*_*i*_| *<* 3 were excluded. For each removed cell and null we computed the gaps to the null median and minimum,

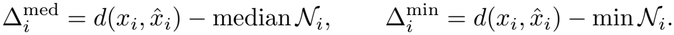

The cumulative distributions compare the observed reconstruction cosine distance with the pooled null, which is the concatenation of all *N*_*i*_.

#### Clustering consistency

We compared the full and ablated runs over all transcripts whose observed positions lie within 40 *µ*m of the patch center in each coordinate, treating noise transcripts as a label of their own. Agreement was measured by the adjusted Rand index (ARI) between the two labelings. As a second measure, let *A* and *B* be the cluster-by-gene count matrices of the two labelings (including a row for those transcripts designated as noise), zero-padded to the same number of rows. The gene reassignments per transcript are

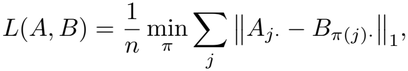

where *n* is the number of transcripts and *π* ranges over row permutations, solved by the Hungarian algorithm. Comparisons over fewer than 30 transcripts were skipped. We also applied both metrics to compare the full run and the platform segmentation, with platform-unassigned transcripts as a single label (analogous to noise).

### De novo cell analysis

All analyses below use Ebb&Flow models trained and applied on the same sample with every detected nucleus supplied. Every Ebb&Flow and platform segmentation cell was typed with the dataset’s cell-type classifier on its own counts, as in the benchmark.

#### De novo fraction and transcript share

Let *D*^*d*^ and *A*^*d*^ be the de novo and nucleus-anchored Ebb&Flow cells of dataset *d*, and let 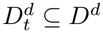 and 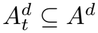 be the subsets of those that are predicted as type *t*. The de novo fraction of dataset *d* is

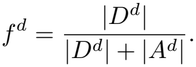

The de novo shares of cells and of transcripts for type *t* pooled across a set of datasets ℒ are given by

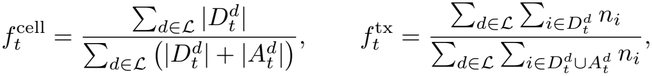

where we recall that *n*_*i*_ is the number of transcripts assigned to cell *i*.

#### De novo fraction versus cell size

We related each type’s de novo fraction to its size under the platform segmentation. The radius of a platform cell is the mean distance of its transcripts to their centroid, and the size of type *t* in a dataset is the median radius over its confirmed platform cells. Transcript radius was used instead of polygon area because platform polygon conventions differ.

Because de novo cells carry fewer transcripts, classifier labels were kept only when confirmed by the label’s own markers. Let *K*_*it*_ = Σ _*g*∈*M*ₜ_ *x*_*ig*_ be the number of type-*t* marker transcripts in cell *i*. A cell *i* labeled *t* is confirmed if *n*_*i*_ ≥ 20 and

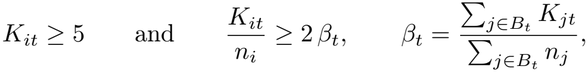

where *B*_*t*_ is the set of cells with at least 20 transcripts labeled a type other than *t*. For CD4+ and CD8+ T cells, *B*_*t*_ also excludes the other T cell type, since their marker sets heavily overlap. The baseline *β*_*t*_ is computed separately in each dataset for Ebb&Flow cells (all anchored and de novo cells) and for platform segmentation cells.

The de novo fraction of type *t* in dataset *d* is then 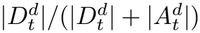, counting confirmed Ebb&Flow cells only. Types were reported in a dataset if they had at least 100 confirmed anchored Ebb&Flow cells and at least 100 confirmed platform cells. We computed the Spearman correlation between size and de novo fraction across types within each dataset with at least four types. For the pooled summary, we took each type’s median size and median de novo fraction across datasets, for types reported in at least three datasets, and computed the Spearman correlation across these medians.

#### Quality of de novo cells

We compared Ebb&Flow de novo cells, Ebb&Flow anchored cells and platform segmentation cells. Each cell was scored on the scoring panel with the per-cell contamination enrichment *c*_*i*_, marker enrichment *m*_*i*_ and contamination-to-marker ratio *ρ*_*i*_ defined above, using the same reference and classifier for all three populations. Because these metrics can depend on transcript count, cells were binned by it. Bins with fewer than 30 cells of a population were omitted. The aggregate panel pools all cells across samples and types. The per-type panels show types with at least 50 de novo cells across the cohort.

#### Recovery of platform nucleus-free cells

A nucleus-free platform cell is a platform cell boundary with no corresponding nucleus boundary. Ebb&Flow never receives these cells as input. A nucleus-free cell counts as recovered if the position of at least one de novo cell (the mean inferred position of its transcripts) falls within its boundary. Several de novo cells in one nucleus-free cell count once, so the recovery rate,

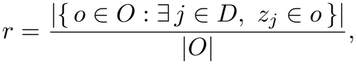

cannot be inflated by stacking. Here *O* is the set of nucleus-free cell polygons, *D* the de novo cells and *z*_*j*_ their positions.

For the null, we fit a two-dimensional Gaussian kernel density estimate (Scott’s rule bandwidth) to the de novo positions alone. Anchored cells were excluded because they sit on detected nuclei and hence systematically away from nucleus-free cells. We drew 1,000 sets of |*D*| points from this density and computed *r* for each. The empirical *p*-value is (1 + #null draws with *r* ≥ *r*_*obs*_)*/*1, 001.

#### DAPI z-stack inspection

For Fig. 4g we used sample P17_LUAD, whose morphology image contains 22 DAPI z-planes spaced 3 *µ*m apart (0.2125 *µ*m per pixel) alongside the focus-stacked composite used by the platform segmentation.

#### Joint embedding of de novo and anchored cells

For each lung sample we embedded de novo and anchored cells together. Anchored cells with fewer than 50 transcripts were excluded to match the de novo floor, and both populations were typed with the classifier on the same profile used for embedding. To compare the populations at matched composition and transcript count, we stratified cells by predicted type and transcript count (bins starting at 50, 100, 200, 500 and 1,000) and drew equal numbers of de novo and anchored cells from each stratum. Strata with fewer than 20 cells of either population, and types with fewer than 50 matchable cells of either population, were dropped. Let *m*_*k*_ be the smaller of the de novo and anchored cell counts in stratum *k*. We drew *m*_*k*_ cells of each population from stratum *k*. If Σ _*k*_ *m*_*k*_ exceeded 10,000, we drew 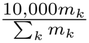 cells (rounded so the total is exactly 10,000).

For each cell *i*, let *κ*_*i*_ be the fraction of its 15 nearest UMAP neighbors (Euclidean, excluding itself) from the other population. For a group *G* of cells, we report

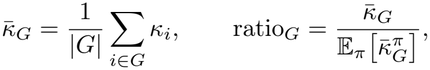

where 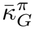 is recomputed after permuting the population labels within (type × transcript-count) strata with the embedding held fixed. The expectation is estimated from 1,000 permutations. A ratio of 1 means the two populations are exchangeable in the embedding, and 0 means they are fully segregated.

The extranuclear analysis repeats this with profiles built only from transcripts that do not overlap a platform nucleus polygon, for both populations. We drew a random pool of 60,000 cells per population from the cells eligible above, rebuilt their profiles from extranuclear transcripts only, reapplied the 50-transcript floor to the extranuclear count and retyped them before the stratified draw.

To identify which genes separate the two populations, we used the full-cell draws above, in which de novo and anchored cells are matched on sample, predicted type and transcript-count bin. For sample *d*, let 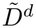 and *Ã*^*d*^ be the drawn de novo and anchored cells and *G* the number of panel genes. Then we calculate the log fold change of *g* as

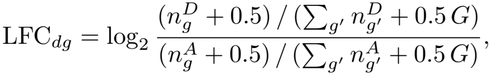

where

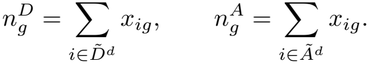

We compute LFC_*dg*_ only for genes with 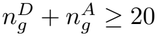. The cohort fold change of a gene is its median over samples, for genes passing in at least six samples.

Nuclear enrichment was computed from the drawn anchored cells, pooled over samples. Let *o*_*g*_ be the number of gene-*g* transcripts overlapping a platform nucleus polygon, *n*_*tg*_ the count of gene *g* in anchored cells of type *t*, and *ϕ*_*t*_ the fraction of all transcripts in type-*t* anchored cells that overlap a nucleus. Then for all genes *g* with at least 50 anchored transcripts, the nuclear enrichment was computed as

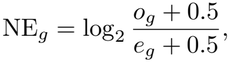

where *e*_*g*_ =Σ_*t*_ *n*_*tg*_*ϕ*_*t*_.

### Vessel analysis

#### Vessel curation

We curated blood vessels in nine lung samples (P4_AAH, P11_AAH, P24_AAH, P17_AIS, P21_AIS, P11_LUAD, P17_LUAD, P21_LUAD and P24_LUAD) with a custom annotation tool that displays H&E alongside immunofluorescence channels. The remaining three lung samples could not be properly aligned to perform the curation. For each vessel the curator drew a lumen polygon and a rotated rectangle enclosing the vessel wall.

#### Vessel wall geometry

We split the lumen boundary into consecutive arcs of roughly 20 *µ*m. Each cell or transcript was assigned to the nearest arc, with its depth calculated as its distance to the lumen. The wall extent of an arc is the median distance from the arc to the edge of the curated rectangle, measured by moving outward perpendicular to the boundary. Each extent was then replaced by the median of itself and its two neighbors’ extents. An arc’s extent is undefined when no outward line from it reaches the rectangle edge within 120 *µ*m. Such arcs used the 75th percentile of the vessel’s defined extents, and every arc used this value when fewer than five arcs had a defined extent. We kept cells and transcripts with 0 < depth ≤ the extent of their arc.

#### Active arcs

Whether an arc carries an ordered wall was decided from marker transcripts alone, at their observed positions, so the criterion does not depend on either segmentation. Each marker was given a layer index: endothelial (PECAM1, VWF, CDH5, CLDN5) = 0, SMC (ACTA2, MYH11) = 1, fibroblast (PDGFRA, DPT, FBLN5) = 2. An arc is active if it holds at least 6 marker transcripts from at least two layers and the Spearman correlation between their depth and layer index is at least 0.3. Vessels with fewer than three active arcs were not scored.

#### Vessel wall structure score

We scored Ebb&Flow cells (anchored and de novo) and platform segmentation cells predicted as endothelial, SMC or fibroblast, placed at their centroids and given the same layer indices. In active arc *a*, a method resolves the arc if it places at least 5 cells there from at least two layers, and *ρ*_*a*_ is then the Spearman correlation between cell depth and layer index. With *P*_*v*_ the active arcs of vessel *v* and *R*_*v*_ ⊆ *P*_*v*_ the resolved ones, the structure score is

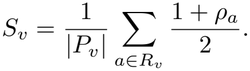

#### *α*SMA/vimentin residual coverage

The wall region of a vessel is the polygon traced by the endpoints of the outward normals at each arc’s extent, minus the lumen. Each wall was rasterized at 0.5 *µ*m per pixel and the *α*SMA/vimentin channel was sampled at pixel centers. Pixels at or above the 90th percentile of in-wall intensity were called stain-positive, and the residual signal *Q*_*v*_ is the stain-positive area not covered by any platform segmentation cell polygon.

We built polygons for Ebb&Flow de novo cells predicted as endothelial, SMC or fibroblast. Each polygon is the convex hull of the cell’s observed transcript positions, or a disk of radius 1.5 *µ*m at their mean when the hull is smaller than 4 *µ*m^2^. Polygons were clipped to the wall, keeping the largest part. With *U*_*v*_ their union, the observed residual coverage is *A*(*Q*_*v*_ ∩ *U*_*v*_)*/A*(*Q*_*v*_), where *A*(·) denotes area.

The geometric null keeps the shape and area of each clipped polygon. In each draw, every polygon was rotated by a uniform angle about its centroid and translated so its centroid lands at a uniform point in the eligible region, the wall minus the platform cell polygons dilated by 1 *µ*m. Points were sampled uniformly by area-weighted triangulation of this region. We drew 1,000 placements per vessel with independent seeds. Vessels with no residual signal, no in-wall de novo polygon, or an eligible region below 4 *µ*m^2^ were not scored.

At the sample level, the coverage of sample *d* is area-weighted across its vessels,

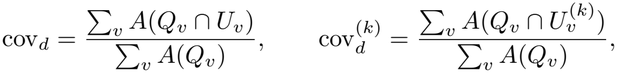

where 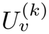 is the *k*-th null placement. Because placements are independent across vessels, summing draw *k* over vessels gives a valid draw from the sample-level null. The empirical *p*-value is 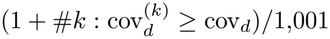.

## Supporting information

Supplemental Results

## Acknowledgements

WT is supported by the NIH/NCI (R37 CA271186, U54 CA274492, P30 CA008748), Break Through Cancer, the Fund for Innovation in Cancer Informatics, the Cancer AI Alliance, the Tow Center for Developmental Oncology, and the Maurice Campbell Initiative at Memorial Sloan Kettering Cancer Center. This work utilized resources from the High Performance Computing Group at Memorial Sloan Kettering Cancer Center.

## Full list of Data Science TeamLab

Cheng-Zhong Zhang, Ethan Cerami, Franziska Michor, Nathalie Agar, Rameen Beroukhim, Ashley Kiemen, Atul Deshpande, Dimitri Sidiropoulos, Genevieve Stein-O’Brien, Leslie Cope, Rachel Karchin, Roy Elias, Kadir Akdemir, Linghua Wang, Charlie Whittaker, Stuart Levine, Andrew McPherson, Benjamin Greenbaum, Niki Schultz, Sohrab Shah, Elana Fertig, Renad Al Ghazawi, Nil Aygun, Archana Balan, Gerard Baquer, Vincent Butty, Nick Ceglia, Jennifer Chen, Yu-Chen Cheng, Andrew Cherniack, Kate Cho, Kyung Serk (Kevin) Cho, Chase Christenson, Simona Cristea, Yibo Dai, Simona Dalin, Ino de Bruijn, Charlie Demurjian, Henry Dewhurst, Huiming Ding, Tom Dougherty, Emma Dyer, Yuval Elhanaty, Jiayi Fan, Sasha (Alexander) Favorov, Andre Forjaz, Samuel Freeman, Alessandro Grande, Christopher Graser, Benjamin Green, Eliyahu Havasov, Jason Hwee, Afrooz Jahedi, Jiahui Jiang, Taisha Joseph, Saurabh Joshi, Nancy Jung, Luciane Kagohara, Jennifer Karlow, Jiaying Lai, Kevin Meza Landeros, Joshua Lau, Nora Lawson, Jake Lee, Hannah Lees, Matt Leventhal, Alex Ling, Lester (Yunzhou) Liu, Yang Liu, Yunhe Liu, Dmitrijs Lvovs, Valentina Matos Romero, Marcus Mendes, Jose Meza Llamosas, Thomas Mitchell, Hideaki Mizuno, Jacob Myers, Matthew Myers, Nataly Naser Al Deen, Siri Palreddy, Sergiu Pasca, Jeffrey Quinn, Sabahat Rahman, Kimal Rajapakshe, Shriya Rangaswamy, Greg Raskind, Shahab Sarmashghi, Manuel Schürch, Alyza Skaist, Alexander Solovyov, Haruna Tomono, Michael Toomey, Chris Tosh, Mesut Unal, Yann Vanrobaeys, Miriam Vines, Jun Wang, Meredith Wetzel, Marc Williams, Juan Xie, Lingqun Ye, Long Yuan, Syed Zaidi, Matthew Zatzman, Haoran Zhang, Bo Zhao, Peter Zheng, Feiyang Huang, Irika Katiyar, Elana Sverdlik.

## Data availability

No new data were generated in this study. All analyses used previously published or publicly released datasets. Colorectal adenocarcinoma, hepatocellular carcinoma, and ovarian cancer samples profiled on Xenium Prime 5K and CosMx 6K, together with their matched scRNA-seq, were obtained from the SPATCH study ^19^. The cervical cancer Xenium Prime 5K ^20^ and Atera ^18^ datasets, and the matched Flex single-cell dataset ^23^, were downloaded from 10x Genomics. CosMx WTx breast cancer, clear cell renal cell carcinoma, and healthy pancreas datasets were made publicly available by Bruker Spatial Biology ^21^, and MERFISH 2.0 breast cancer and colorectal cancer datasets were made publicly available by Vizgen ^22^. Single-cell references for these datasets were drawn from published atlases of breast cancer ^24^, colorectal cancer ^25^, clear cell renal cell carcinoma ^26^, and pancreas ^27^.

The 12-sample lung precursor and adenocarcinoma cohort (Xenium Prime 5K with a 100-gene custom add-on panel, with matched H&E and immunofluorescence images) was obtained from the authors of Peng et al. ^9^, and the Lung Cancer Atlas (LuCA) ^28^ served as its single-cell reference. Requests for access to the lung cohort should be directed to the authors of the original study.

A full list of datasets and their single-cell references is given in Supplementary Table 1.

## Code availability

Ebb&Flow is open source and available at https://github.com/tansey-lab/ebbf, including code for model training and inference. Code to reproduce the analyses and figures in this paper is available at https://github.com/tansey-lab/ebbf_analysis. Single-cell reference construction and all benchmark metrics are implemented in the `scref` package, available at https://github.com/tansey-lab/scref.

## References

[1] Kok Hao Chen, Alistair N. Boettiger, Jeffrey R. Moffitt, Siyuan Wang, and Xiaowei Zhuang. Spatially resolved, highly multiplexed RNA profiling in single cells. Science, 348(6233):aaa6090, 2015.

[2] Shanshan He, Ruchir Bhatt, Carl Brown, Emily A. Brown, Derek L. Buhr, Kan Chantranuvatana, Patrick Danaher, Dwayne Dunaway, Ryan G. Garrison, Gary Geiss, Mark T. Gregory, Margaret L. Hoang, Rustem Khafizov, Emily E. Killingbeck, Dae Kim, Tae Kyung Kim, Youngmi Kim, Andrew Klock, Mithra Korukonda, Alecksandr Kutchma, Zachary R. Lewis, Yan Liang, Jeffrey S. Nelson, Giang T. Ong, Evan P. Perillo, Joseph C. Phan, Tien Phan-Everson, Erin Piazza, Tushar Rane, Zachary Reitz, Michael Rhodes, Alyssa Rosenbloom, David Ross, Hiromi Sato, Aster W. Wardhani, Corey A. Williams-Wietzikoski, Lidan Wu, and Joseph M. Beechem. High-plex imaging of RNA and proteins at subcellular resolution in fixed tissue by spatial molecular imaging. Nature Biotechnology, 40(12):1794–1806, 2022.

[3] Amanda Janesick, Robert Shelansky, Andrew D. Gottscho, Florian Wagner, Stephen R. Williams, Morgane Rouault, Ghezal Beliakoff, Carolyn A. Morrison, Michelli F. Oliveira, Jordan T. Sicherman, Andrew Kohlway, Jawad Abousoud, Tingsheng Yu Drennon, Seayar H. Mohabbat, Sarah E. B. Taylor, and 10x Development Teams. High resolution mapping of the tumor microenvironment using integrated single-cell, spatial and in situ analysis. Nature Communications, 14(1):8353, 2023.

[4] Shaocheng Wu, Mohita Mahajan, Maarten van der Linde, ChunFang Zhu, Robert B West, David van IJzendoorn, and Magdalena Matusiak. Resolving the immune response across clonal cancer evolution in situ with Atera whole transcriptome profiling. bioRxiv, 2026. doi: 10.64898/2026.08.03.741871.

[5] Christine Yiwen Yeh, Karmen Aguirre, Olivia Laveroni, Subin Kim, Aihui Wang, Brooke Liang, Xiaoming Zhang, Lucy M. Han, Raeline Valbuena, Michael C. Bassik, Young-Min Kim, Sylvia K. Plevritis, Michael P. Snyder, Brooke E. Howitt, and Livnat Jerby. Mapping spatial organization and genetic cell-state regulators to target immune evasion in ovarian cancer. Nature Immunology, 25(10):1943–1958, 2024.

[6] Jiayi Fan, John Hood, James Strong, Jeffrey F Quinn, Yibo Dai, Data Science TeamLab, Aaron Schein, Kenny Kwok Hei Yu, and Wesley Tansey. Decoding multicellular communication motifs from spatial transcriptomics with ALARMIST. bioRxiv, 2026. doi: 10.64898/2026.05.21.726986.

[7] Jeffrey R. Moffitt, Dhananjay Bambah-Mukku, Stephen W. Eichhorn, Eric Vaughn, Karthik Shekhar, Julio D. Perez, Nimrod D. Rubinstein, Junjie Hao, Aviv Regev, Catherine Dulac, and Xiaowei Zhuang. Molecular, spatial, and functional single-cell profiling of the hypothalamic preoptic region. Science, 362(6416):eaau5324, 2018.

[8] Meng Zhang, Stephen W. Eichhorn, Brian Zingg, Zizhen Yao, Kaelan Cotter, Hongkui Zeng, Hongwei Dong, and Xiaowei Zhuang. Spatially resolved cell atlas of the mouse primary motor cortex by MERFISH. Nature, 598 (7879):137–143, 2021.

[9] Fuduan Peng, Ansam Sinjab, Yibo Dai, Warapen Treekitkarnmongkol, Sujuan Yang, Lorena I. Gomez Bolanos, Tieling Zhou, Minyue Chen, Alejandra G. Serrano, Avantika Krishna, Nastaran Karimi, Manvi Sharma, Akshay Basi, Guangsheng Pei, Jianlong Liao, Yunhe Liu, Jiping Feng, Zahraa Rahal, Yang Liu, Jiahui Jiang, Kai Yu, Tala Noun, Yuejiang Liu, Khaja Khan, Kyung Serk Cho, Jichao Chen, Luisa M. Solis, Sarah Mazzilli, Steven Dubinett, Tina Cascone, Avrum E. Spira, Stephen Swisher, Naoe Jimbo, Takuo Hayashi, Satsuki Kishikawa, Kazuya Takamochi, Tomoo Itoh, Takashi Yao, Kenji Suzuki, Neda Kalhor, Ignacio I. Wistuba, Mingyao Li, Seyed Javad Moghaddam, Junya Fujimoto, Jared Burks, Jeffrey Myers, Kadir Akdemir, Linghua Wang, and Humam Kadara. Multimodal spatial-omics reveal co-evolution of alveolar progenitors and proinflammatory niches in progression of lung precursor lesions. Cancer Cell, 44(2):321–339, 2026.

[10] Jonathan Mitchel, Teng Gao, Viktor Petukhov, Eli Cole, and Peter V. Kharchenko. Impact and correction of segmentation errors in spatial transcriptomics. Nature Genetics, 58(2):434–444, 2026.

[11] Viktor Petukhov, Rosalind J Xu, Ruslan A Soldatov, Paolo Cadinu, Konstantin Khodosevich, Jeffrey R Moffitt, and Peter V Kharchenko. Cell segmentation in imaging-based spatial transcriptomics. Nature Biotechnology, 40 (3):345–354, 2022.

[12] Daniel C Jones, Anna E Elz, Azadeh Hadadianpour, Heeju Ryu, David R Glass, and Evan W Newell. Cell simulation as cell segmentation. Nature Methods, 22(6):1331–1342, 2025.

[13] Elyas Heidari, Andrew Moorman, Dániel Unyi, Nikhita Pasnuri, Gleb Rukhovich, Domenico Calafato, Anna Mathioudaki, Joseph M Chan, Tal Nawy, Moritz Gerstung, et al. Segger: Fast and accurate cell segmentation of imaging-based spatial transcriptomics data. bioRxiv, 2025.

[14] Yaron Lipman, Ricky TQ Chen, Heli Ben-Hamu, Maximilian Nickel, and Matthew Le. Flow matching for generative modeling. In The Eleventh International Conference on Learning Representations, 2023.

[15] Michael S Albergo, Nicholas M Boffi, and Eric Vanden-Eijnden. Stochastic interpolants: A unifying framework for flows and diffusions. Journal of Machine Learning Research, 26:1–80, 2025.

[16] Prafulla Dhariwal and Alexander Nichol. Diffusion models beat GANs on image synthesis. Advances in Neural Information Processing Systems, 34:8780–8794, 2021.

[17] Olaf Ronneberger, Philipp Fischer, and Thomas Brox. U-Net: Convolutional networks for biomedical image segmentation. In International Conference on Medical Image Computing and Computer-assisted Intervention, pages 234–241, 2015.

[18] 10x Genomics. Preview Data: Atera In Situ Gene Expression, FFPE Human Cervical Cancer. Atera dataset analyzed using Atera Onboard Analysis (dev), 10x Genomics, 2026. URL https://www.10xgenomics.com/datasets/atera-wta-ffpe-human-cervical-cancer. Xenium Explorer Output Bundle. Accessed: 2026-04-21.

[19] Pengfei Ren, Rui Zhang, Yunfeng Wang, Peng Zhang, Ce Luo, Suyan Wang, Xiaohong Li, Zongxu Zhang, Yanping Zhao, Yufeng He, Haorui Zhang, Yufeng Li, Zhidong Gao, Xiuping Zhang, Yahui Zhao, Zhihua Liu, Yuanguang Meng, Zhe Zhang, and Zexian Zeng. Systematic benchmarking of high-throughput subcellular spatial transcriptomics platforms across human tumors. Nature Communications, 16(1):9232, 2025.

[20] 10x Genomics. FFPE Human Cervical Cancer with 5K Human Pan Tissue and Pathways Panel plus 100 Custom Genes. In Situ Gene Expression dataset analyzed using Xenium Onboard Analysis v3.0.0, 10x Genomics, 2024. URL https://www.10xgenomics.com/datasets/xenium-prime-ffpe-human-cervical-cancer. Accessed: 2026-04-21.

[21] Rustem Khafizov, Erin Piazza, Yi Cui, Michael Patrick, Evelyn Metzger, Daniel McGuire, Dwayne Dunaway, Patrick Danaher, Margaret L Hoang, Andrew Grootsky, Megan Vandenberg, Shanshan He, Rachel Liu, Michael McKean, Michael Rhodes, and Joseph M Beechem. Sub-cellular imaging of the entire protein-coding human transcriptome (18933-plex) on FFPE tissue using spatial molecular imaging. bioRxiv, 2024. URL https://www.biorxiv.org/content/early/2024/12/03/2024.11.27.625536.

[22] Lizhi He, Bin Wang, Timothy Wiggin, Renchao Chen, Hao Wang, Bing Yang, Sudhir Gopal Tattikota, Lizi Maziashvili, Tong Zhang, Sainitya Revuru, Shichen Wang, Shradha Patil, Yijia Sun, Yi Sun, Man Li, Yuan Cai, Lingxian Wu, Natalia Pentrenko, Angela Vasaturo, Manisha Ray, George Emanuel, and Jiang He. MERFISH 2.0, an ultra-sensitive single-cell spatial transcriptomics imaging chemistry across diverse tissue types. bioRxiv, 2026. URL https://www.biorxiv.org/content/early/2026/03/07/2026.03.06.710199.

[23] 10x Genomics. Human Cervical Cancer FFPE Single Cell Gene Expression Flex (Next GEM). Flex dataset analyzed using Cell Ranger v8.0.1, 10x Genomics, 2024. URL https://www.10xgenomics.com/datasets/17k-human-cervical-cancer-scFFPE. Accessed: 2026-04-21.

[24] Andrew Chen, Lina Kroehling, Christina S Ennis, Gerald V Denis, and Stefano Monti. A highly resolved integrated single-cell atlas of human breast cancers. NAR Genomics and Bioinformatics, 8(1), 03 2026.

[25] Karin Pelka, Matan Hofree, Jonathan H. Chen, Siranush Sarkizova, Joshua D. Pirl, Vjola Jorgji, Alborz Bejnood, Danielle Dionne, William H. Ge, Katherine H. Xu, Sherry X. Chao, Daniel R. Zollinger, David J. Lieb, Jason W. Reeves, Christopher A. Fuhrman, Margaret L. Hoang, Toni Delorey, Lan T. Nguyen, Julia Waldman, Max Klapholz, Isaac Wakiro, Ofir Cohen, Julian Albers, Christopher S. Smillie, Michael S. Cuoco, Jingyi Wu, Mei ju Su, Jason Yeung, Brinda Vijaykumar, Angela M. Magnuson, Natasha Asinovski, Tabea Moll, Max N. Goder-Reiser, Anise S. Applebaum, Lauren K. Brais, Laura K. DelloStritto, Sarah L. Denning, Susannah T. Phillips, Emma K. Hill, Julia K. Meehan, Dennie T. Frederick, Tatyana Sharova, Abhay Kanodia, Ellen Z. Todres, Judit Jané-Valbuena, Moshe Biton, Benjamin Izar, Conner D. Lambden, Thomas E. Clancy, Ronald Bleday, Nelya Melnitchouk, Jennifer Irani, Hiroko Kunitake, David L. Berger, Amitabh Srivastava, Jason L. Hornick, Shuji Ogino, Asaf Rotem, Sébastien Vigneau, Bruce E. Johnson, Ryan B. Corcoran, Arlene H. Sharpe, Vijay K. Kuchroo, Kimmie Ng, Marios Giannakis, Linda T. Nieman, Genevieve M. Boland, Andrew J. Aguirre, Ana C. Anderson, Orit Rozenblatt-Rosen, Aviv Regev, and Nir Hacohen. Spatially organized multicellular immune hubs in human colorectal cancer. Cell, 184(18):4734–4752.e20, 2021.

[26] Chirag Krishna, Renzo G. DiNatale, Fengshen Kuo, Raghvendra M. Srivastava, Lynda Vuong, Diego Chowell, Sounak Gupta, Chad Vanderbilt, Tanaya A. Purohit, Ming Liu, Emily Kansler, Briana G. Nixon, Ying-Bei Chen, Vladimir Makarov, Kyle A. Blum, Kyrollis Attalla, Stanley Weng, Michael L. Salmans, Mahdi Golkaram, Li Liu, Shile Zhang, Raakhee Vijayaraghavan, Traci Pawlowski, Victor Reuter, Maria I. Carlo, Martin H. Voss, Jonathan Coleman, Paul Russo, Robert J. Motzer, Ming O. Li, Christina S. Leslie, Timothy A. Chan, and A. Ari Hakimi. Single-cell sequencing links multiregional immune landscapes and tissue-resident T cells in ccRCC to tumor topology and therapy efficacy. Cancer Cell, 39(5):662–677.e6, 2021.

[27] Elisabetta Mereu, Diego Balboa, Johannes Liebig, Aitor Gonzalez-Herrero, Anna Martinez Casals, Mariya Mardamshina, Fanny Mollandin, Felix Schicktanz, Alexander Sudy, Luca Tosti, Maarten van Agen, Valerie Vandenbempt, Dana Avrahami, Frederic Ballllosera Navarro, Edgar Bernardo, Frida Björklund, Robert Lorenz Chua, Marten Engelse, Javier García-Hurtado, Nathalie Groen, Maaike Hanegraaf, Pablo Iañez, Katharina Jechow, Björn Konukiewitz, Christian Lawerenz, Nadja Lewandowski-Hoppe, Domenica Marchese, Mauro J. Muraro, Silvia Pellegrini, Valeria Sordi, Ulrike Taron, Foo Wei Ten, Timo Trefzer, Sven Twardziok, Johannes Wirth, Françoise Carlotti, Eelco de Koning, Jorge Ferrer, Benjamin Glaser, Holger Heyn, Emma Lundberg, Lorenzo Piemonti, Katja Steiger, Alexander van Oudenaarden, Wilko Weichert, Christian Conrad, and Roland Eils. A single-cell multi-omic atlas of the human pancreas reveals potential for cellular plasticity across development, health, and disease. Cell Metabolism, 38(9):1896–1915.e12, 2026.

[28] Stefan Salcher, Gregor Sturm, Lena Horvath, Gerold Untergasser, Christiane Kuempers, Georgios Fotakis, Elisa Panizzolo, Agnieszka Martowicz, Manuel Trebo, Georg Pall, Gabriele Gamerith, Martina Sykora, Florian Augustin, Katja Schmitz, Francesca Finotello, Dietmar Rieder, Sven Perner, Sieghart Sopper, Dominik Wolf, Andreas Pircher, and Zlatko Trajanoski. High-resolution single-cell atlas reveals diversity and plasticity of tissue-resident neutrophils in non-small cell lung cancer. Cancer Cell, 40(12):1503–1520, 2022.

[29] Clarence Yapp, Ajit J Nirmal, Felix Zhou, Alex YH Wong, Juliann B Tefft, Yi Daniel Lu, Zhiguo Shang, Zoltan Maliga, Paula Montero Llopis, George F Murphy, et al. Highly multiplexed 3D profiling of cell states and immune niches in human tumors. Nature Methods, 22(10):2180–2193, 2025.

[30] Masamitsu Sone, Tetsutaro Hayashi, Hiroshi Tarui, Kiyokazu Agata, Masatoshi Takeichi, and Shinichi Nakagawa. The mRNA-like noncoding RNA Gomafu constitutes a novel nuclear domain in a subset of neurons. Journal of Cell Science, 120(15):2498–2506, 2007.

[31] Tanmoy Mondal, Santhilal Subhash, Roshan Vaid, Stefan Enroth, Sireesha Uday, Björn Reinius, Sanhita Mitra, Arif Mohammed, Alva Rani James, Emily Hoberg, et al. MEG3 long noncoding RNA regulates the TGF-β pathway genes through formation of RNA–DNA triplex structures. Nature Communications, 6(7743), 2015.

[32] Sikandar Azam, Shuai Hou, Baohui Zhu, Weijie Wang, Tian Hao, Xiangxue Bu, Misbah Khan, and Haixin Lei. Nuclear retention element recruits U1 snRNP components to restrain spliced lncRNAs in the nucleus. RNA Biology, 16(8):1001–1009, 2019.

[33] Xin Sui, Jennifer A. Lo, Shuchen Luo, Yichun He, Zefang Tang, Zuwan Lin, Dániel L. Barabási, Yiming Zhou, Wendy Xueyi Wang, Jia Liu, and Xiao Wang. Scalable spatial single-cell transcriptomics and translatomics in 3D thick tissue blocks. Nature Methods, 22(12):2574–2584, 2025.

[34] Alexander Tong, Kilian Fatras, Nikolay Malkin, Guillaume Huguet, Yanlei Zhang, Jarrid Rector-Brooks, Guy Wolf, and Yoshua Bengio. Improving and generalizing flow-based generative models with minibatch optimal transport. Transactions on Machine Learning Research, pages 1–34, 2024.

[35] Aram-Alexandre Pooladian, Heli Ben-Hamu, Carles Domingo-Enrich, Brandon Amos, Yaron Lipman, and Ricky TQ Chen. Multisample flow matching: Straightening flows with minibatch couplings. In International Conference on Machine Learning, pages 28100–28127, 2023.

[36] Noam Issachar, Mohammad Salama, Raanan Fattal, and Sagie Benaim. Designing a conditional prior distribution for flow-based generative models. Transactions on Machine Learning Research, 2025.

[37] Ricky T. Q. Chen. torchdiffeq, 2018. URL https://github.com/rtqichen/torchdiffeq.

[38] John R Dormand and Peter J Prince. A family of embedded Runge-Kutta formulae. Journal of Computational and Applied Mathematics, 6(1):19–26, 1980.

[39] Antoine de Mathelin, Jeffrey F. Quinn, Christopher Tosh, Data Science TeamLab, and Wesley Tansey. CellConsensus: An agent-curated atlas for automatic cell typing. bioRxiv, 2026. doi: 10.64898/2026.08.07.743503.

