## Supplemental Results for "Flow matching-based transcript assignment with EBB&Flow"

### A Supplemental results

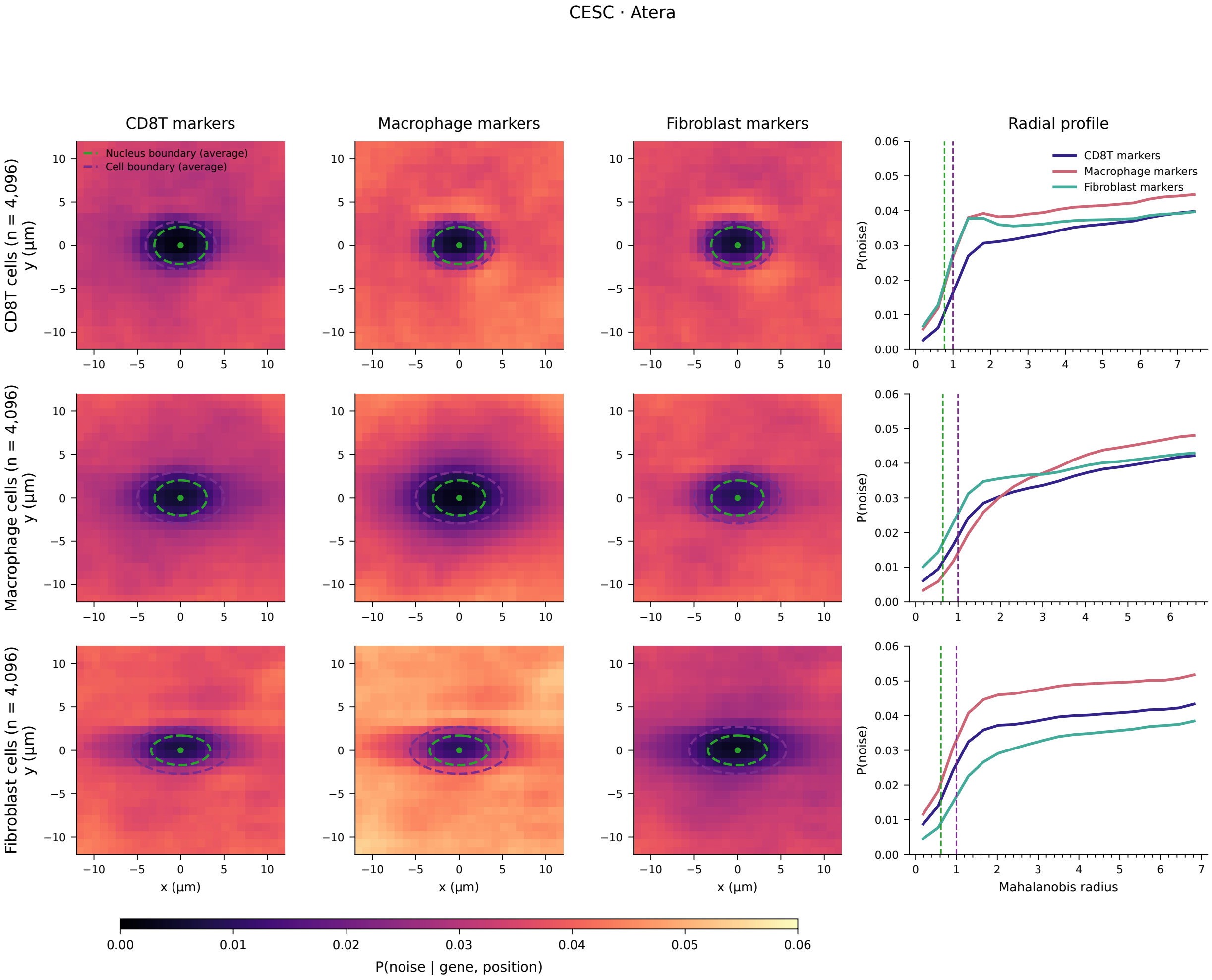



**Supplementary Figure 1: Ebb&Flow noise fields on 10x Atera CESC data.**
Noise fields at $t = 0$, averaged over 4,096 patches per center-cell type (rows) and grouped by marker set (columns), aligned to the center cell's principal axes. Right, radial profiles versus Mahalanobis radius.

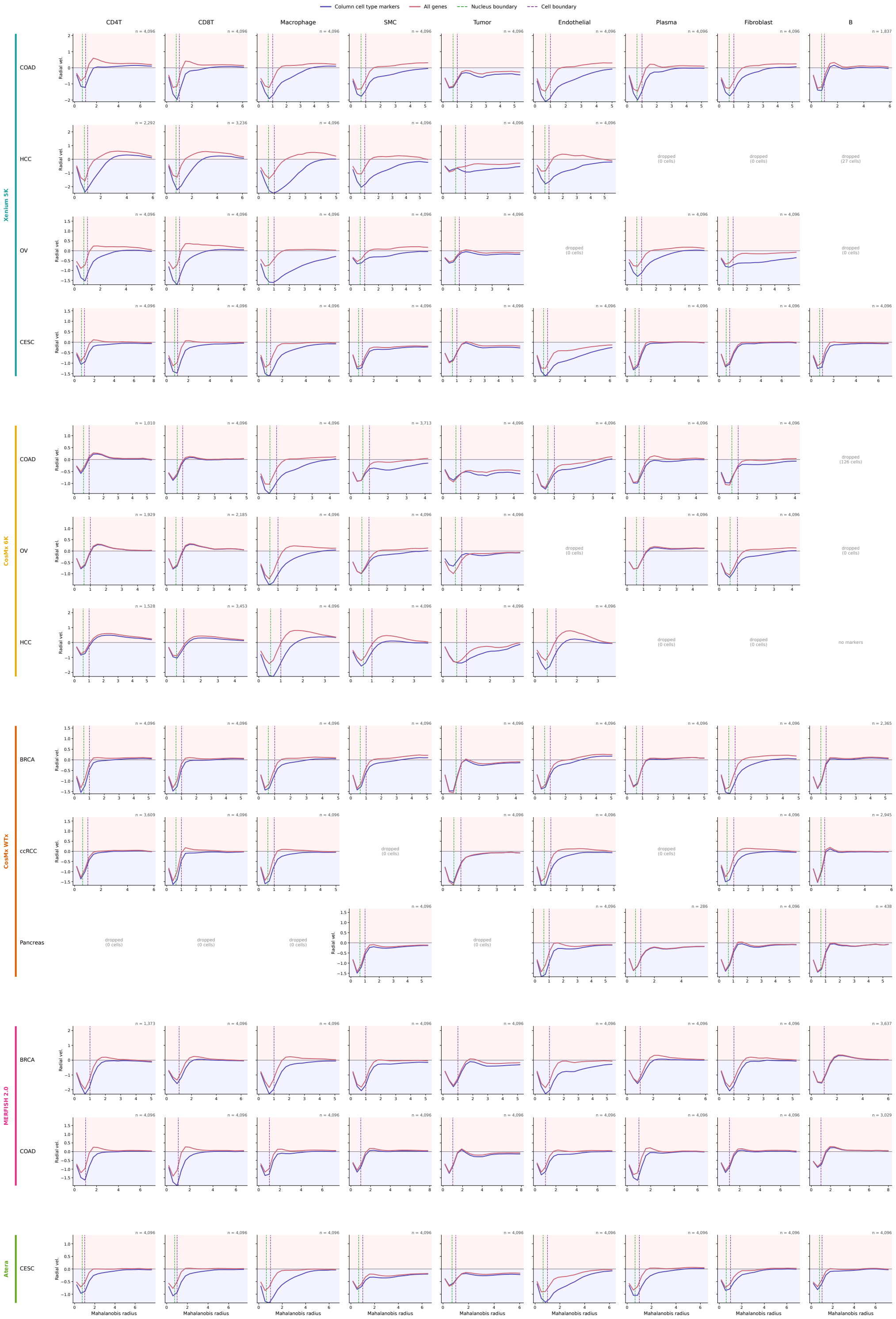


**Supplementary Figure 2: Ebb&Flow vector fields.**

Radial velocity profiles as a function of Mahalanobis radius broken down by cell type and dataset. Dashed lines show average nucleus (green) and cell (purple) boundaries/radii. $n$ denotes the number of patches the vector fields were averaged over.

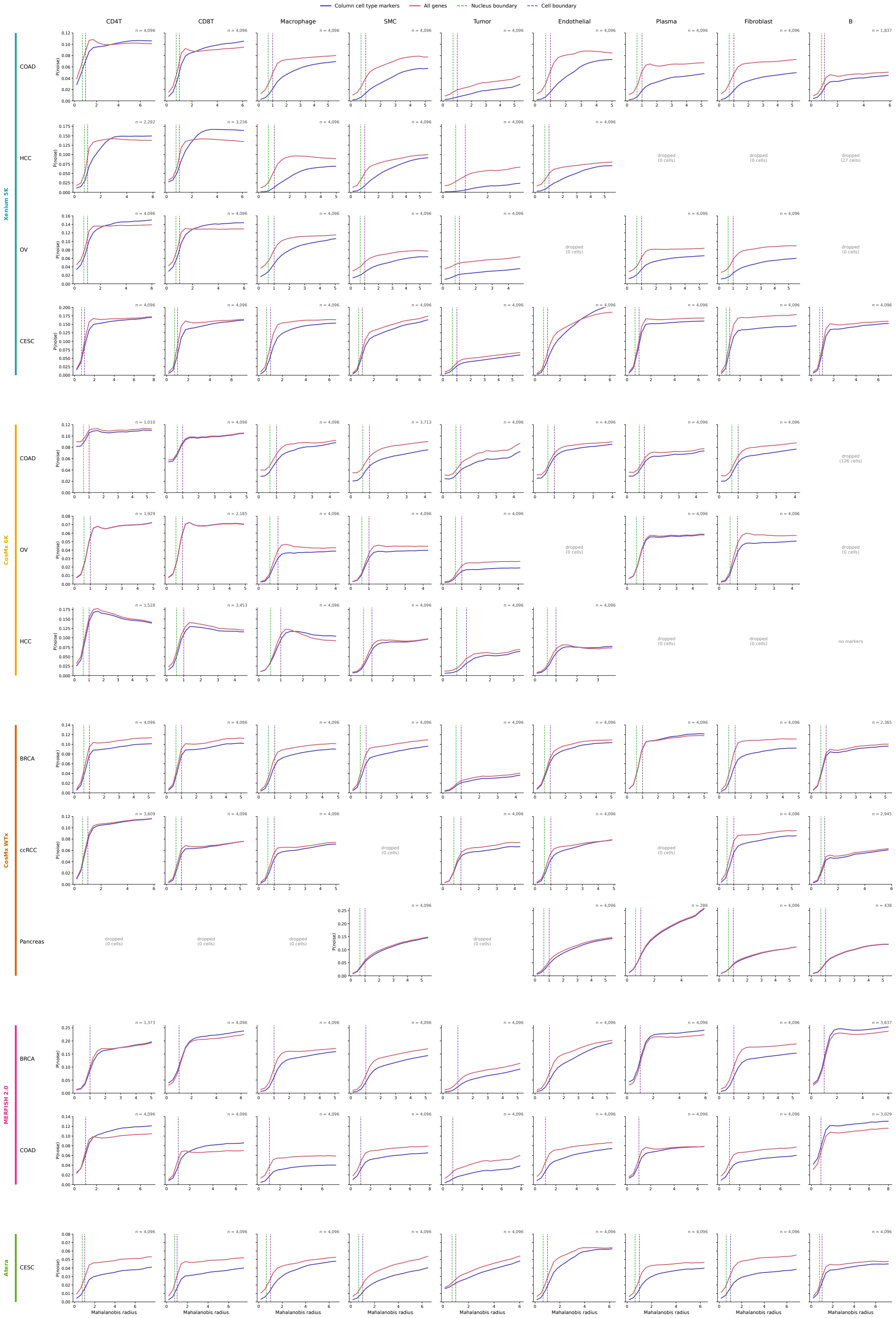


**Supplementary Figure 3: Ebb&Flow noise fields.**
Radial noise profiles as a function of Mahalanobis radius broken down by cell type and dataset. Dashed lines show average nucleus (green) and cell (purple) boundaries/radii. $n$ denotes the number of patches the noise fields were averaged over.

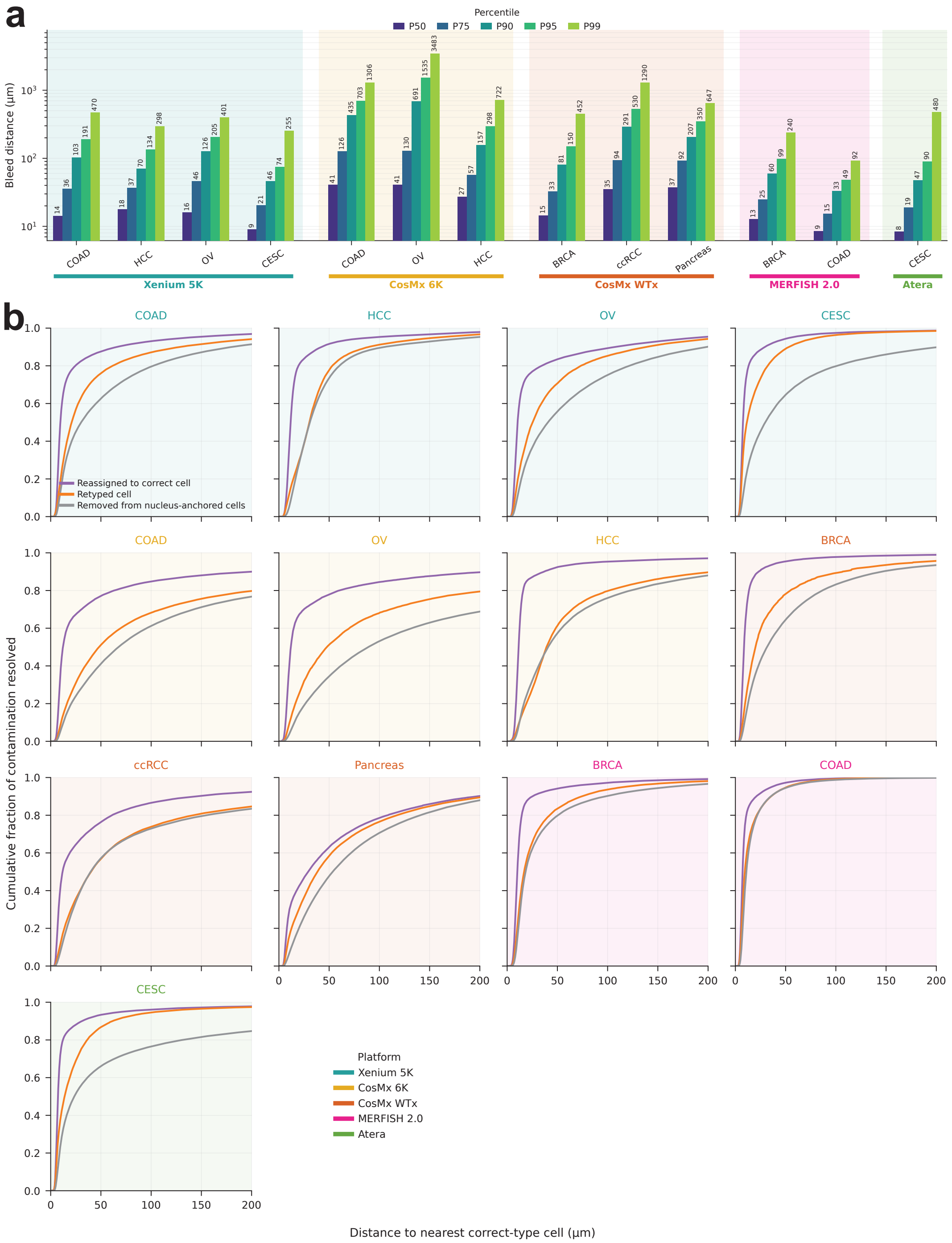


**Supplementary Figure 4: Ebb&Flow bleed attribution.**

**(a)** For each transcript scored as contaminating under the platform segmentation but not under Ebb&Flow, distance from its platform segmentation host cell to the nearest platform segmentation cell of the appropriate type, shown as percentiles (P50–P99) for transcripts resolved by reassignment to a correct-type cell or by retyping of the host, broken down by dataset and platform. **(b)** Cumulative fraction of resolved contaminating transcripts versus distance to the nearest correct-type cell, decomposed by resolution mechanism (reassignment, retyping, removal from nucleus-anchored cells), broken down by dataset.

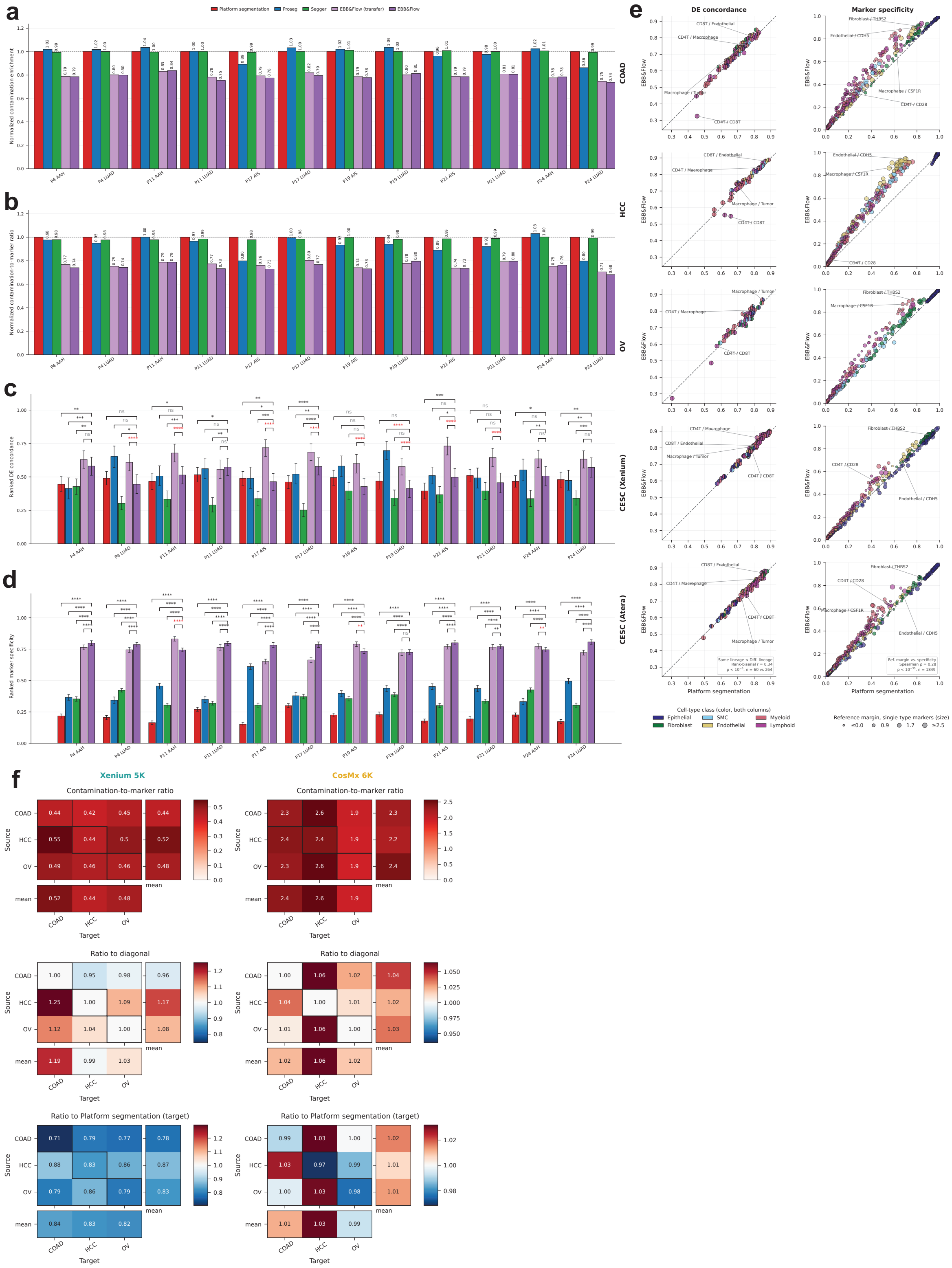



**Supplementary Figure 5: Ebb&Flow transfer learning and downstream metrics.**

**Supplementary Figure 5 (continued)**

**(a–d)** Cross-sample transfer in a 12-sample lung tissue cohort (Xenium Prime 5K). Ebb&Flow (transfer) averages the performance of the 11 models trained on the other samples and applied to the target. **(a,b)** Contamination enrichment (a) and contamination-to-marker ratio (b), averaged over cell types and normalized to Platform segmentation. Lower is better. **(c,d)** Mean ranking (best, 1; worst, 0) for DE concordance (c) and marker specificity (d), with 95% bootstrap confidence intervals. $p$-values denote one-sided paired Wilcoxon tests comparing Ebb&Flow to other method (* $p < 0.05$, ** $p < 0.01$, *** $p < 0.001$, **** $p < 10^{-4}$, ns not significant). Red denotes Ebb&Flow performs significantly worse. **(e)** Ebb&Flow performance vs platform segmentation. Dashed line denotes the identity. Left: DE concordance on each cell type pair, with halves colored by lineage. $p$-value denotes one-sided Mann–Whitney U test comparing same-lineage pairs vs different-lineage pairs on platform segmentation value. $n$ denotes same lineage count vs different lineage count, pooled across datasets. Right: Marker specificity on each cell type/marker gene pair, colored by cell type lineage and sized by reference margin between given cell type and next closest cell type. Genes were restricted to those that are markers for a single cell type. Spearman correlation (and corresponding $p$-value) computed between platform segmentation value and reference margin. $n$ denotes number of cell type/marker gene pairs, pooled across datasets. **(f)** Cross-tissue transfer contamination-to-marker ratio for Ebb&Flow on three tissues evaluated separately on two platforms. Top row: raw ratio value. Middle row: ratio relative to diagonal (target-trained) model. Bottom row: ratio relative to platform segmentation performance on the target tissue.

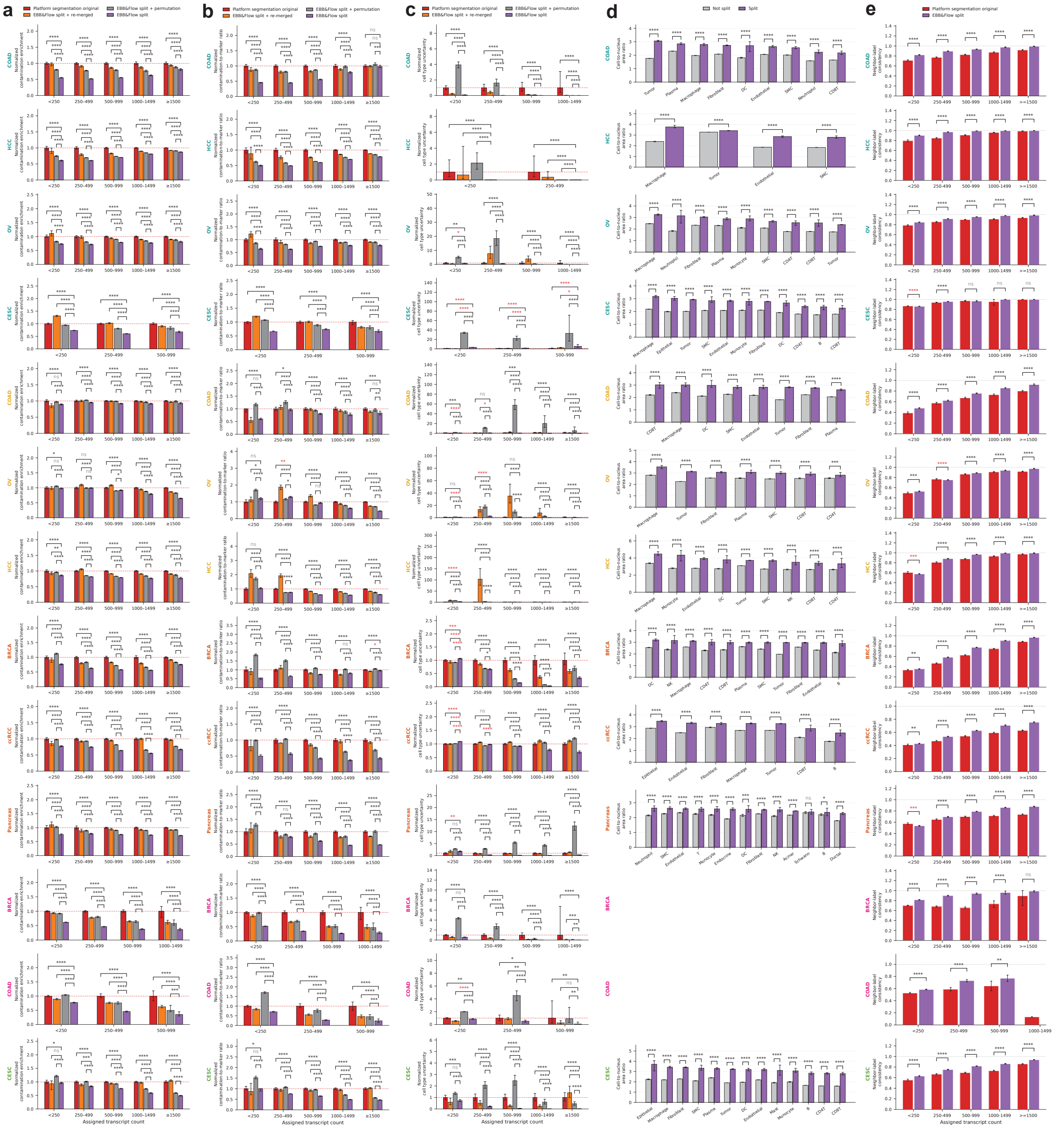


**Supplementary Figure 6: Split-cell analyses across benchmark datasets.**

**(a–c)** Contamination enrichment (a), contamination-to-marker ratio (b) and cell type uncertainty (c), normalized to the median of original cells in each stratum (dashed line). Bars show medians, with 95% bootstrap CIs. Red stars mark split cells that are significantly worse. **(d)** Cell-to-nucleus area ratio of platform segmentation cells that EBB&FLOW split versus all others, broken down by cell type. **(e)** Fraction of each cell's 15 nearest UMAP neighbors sharing its predicted type, comparing original and split cells. Bars show means, with 95% bootstrap CIs. In all panels, $p$-values denote one-sided Mann–Whitney U test (* $p < 0.05$, ** $p < 0.01$, *** $p < 0.001$, **** $p < 10^{-4}$, ns not significant).

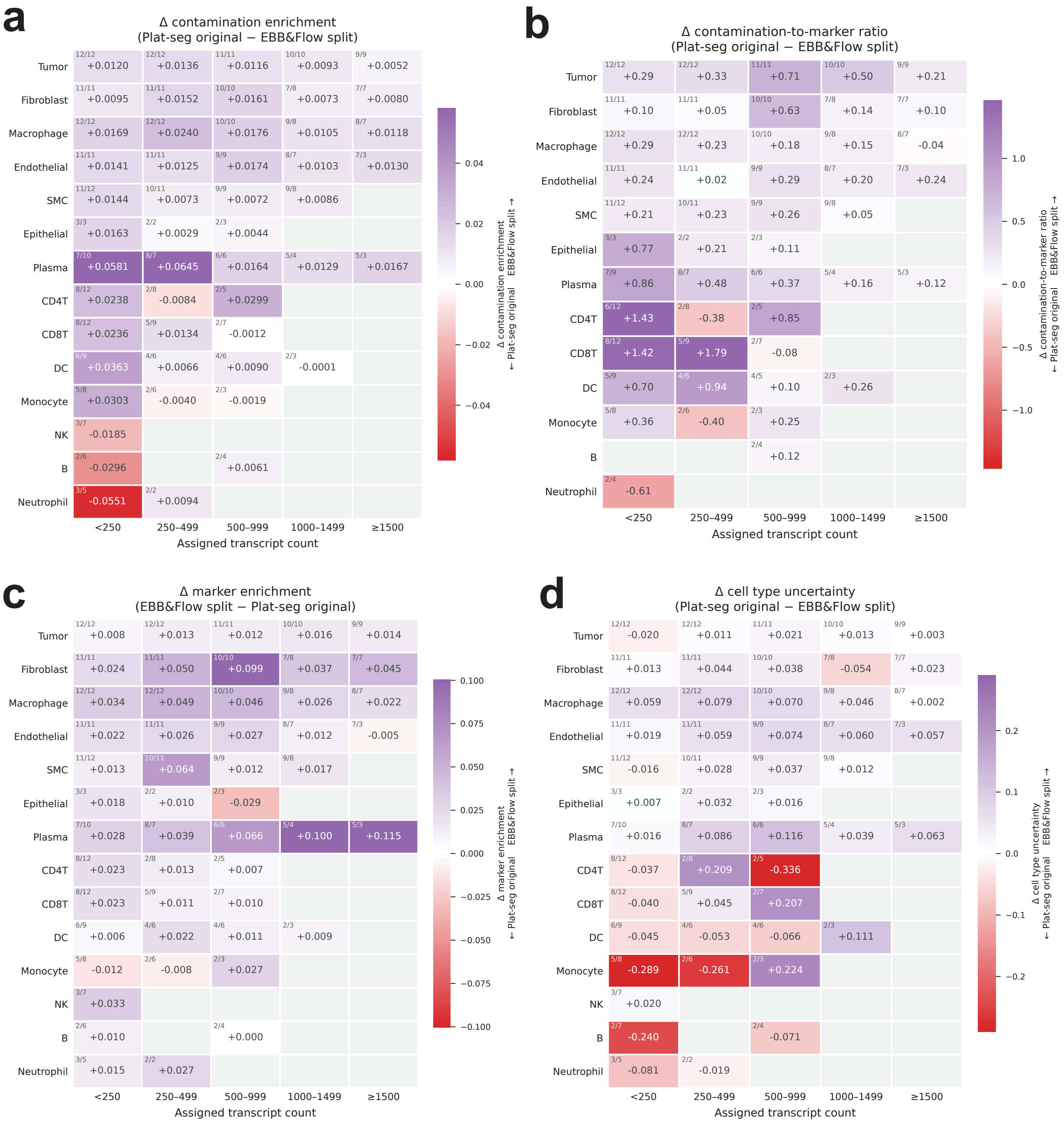



**Supplementary Figure 7: Split-cell analyses across cell types.**

Difference between original platform segmentation cells and Ebb&Flow split cells of the same predicted type and assigned transcript count, across 13 benchmark datasets. Each method's performance value is averaged within each dataset (at least 30 cells), then across its contributing datasets. Numbers give contributing datasets (original/split). Gray tiles have fewer than two datasets on either side. Positive values (purple) favor split cells. Rows are cell types with at least 50 cells in at least three datasets. **(a)** Contamination enrichment. **(b)** Contamination-to-marker ratio. **(c)** Marker enrichment. **(d)** Cell type uncertainty.

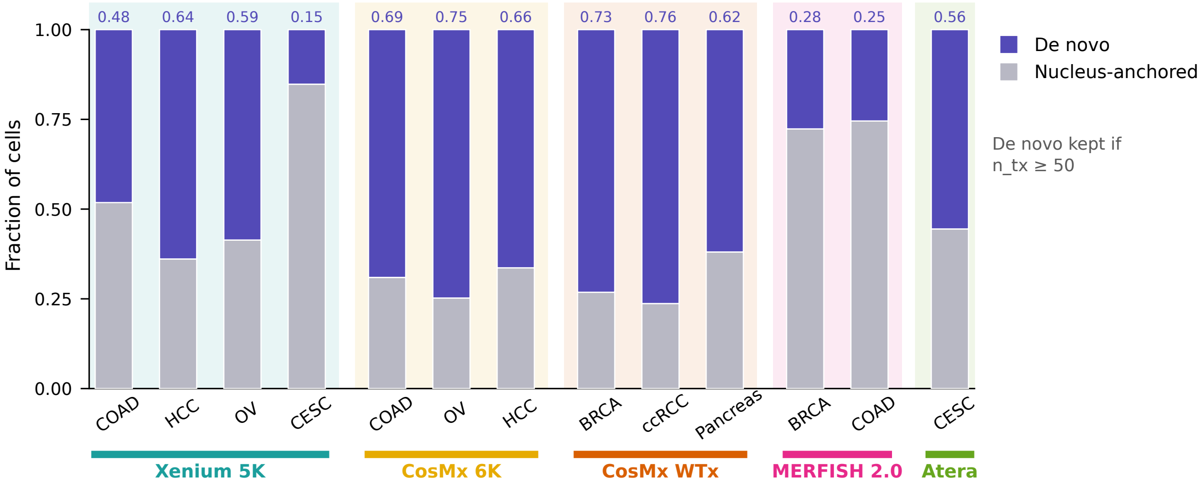


**Supplementary Figure 8: De novo cells make up 15–76% of Ebb&Flow cells across platforms and tissues.**

Fraction of Ebb&Flow cells that are nucleus-anchored (gray) or de novo (indigo) in each dataset. Numbers denote the de novo fraction.

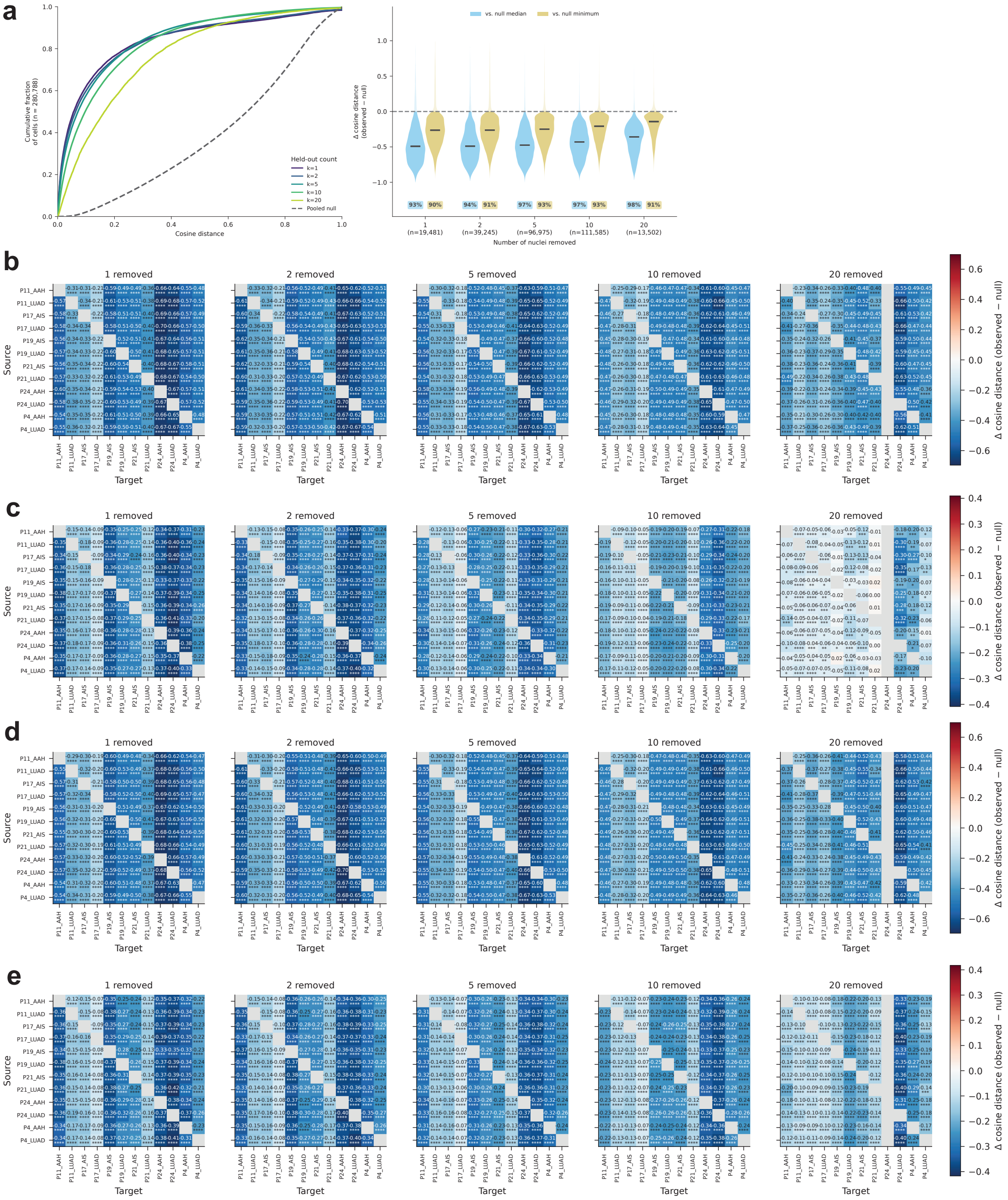


**Supplementary Figure 9: Ebb&Flow recovers ablated nuclei in simulation.**

Nuclear ablation experiments pooled over 132 ordered pairs of 12 lung tissue Xenium Prime 5K samples. **(a)** Neighboring-cell null comparison. $n = 280{,}788$ held-out cells. Left: cumulative distribution of the observed cosine distance between each removed cell and its de novo reconstruction. Dashed line is the pooled null. Right: per-cell difference in cosine distance (observed − null) against the null median (blue) and null minimum (gold; the most similar neighboring cell). Percentages give the fraction of cells with difference $< 0$. **(b–e)** Median difference (observed − null) across source (model-trained)/target pairs, broken down by number of nuclei ablated/removed. Negative values (blue) mean recovery beats the null. $p$-values denote one-sided Wilcoxon signed-rank test (* $p < 0.05$, ** $p < 0.01$, *** $p < 0.001$, **** $p < 10^{-4}$). **(b)** Specificity null versus null median. **(c)** Specificity null versus null minimum. **(d)** Neighboring-cell null versus null median. **(e)** Neighboring-cell null versus null minimum.

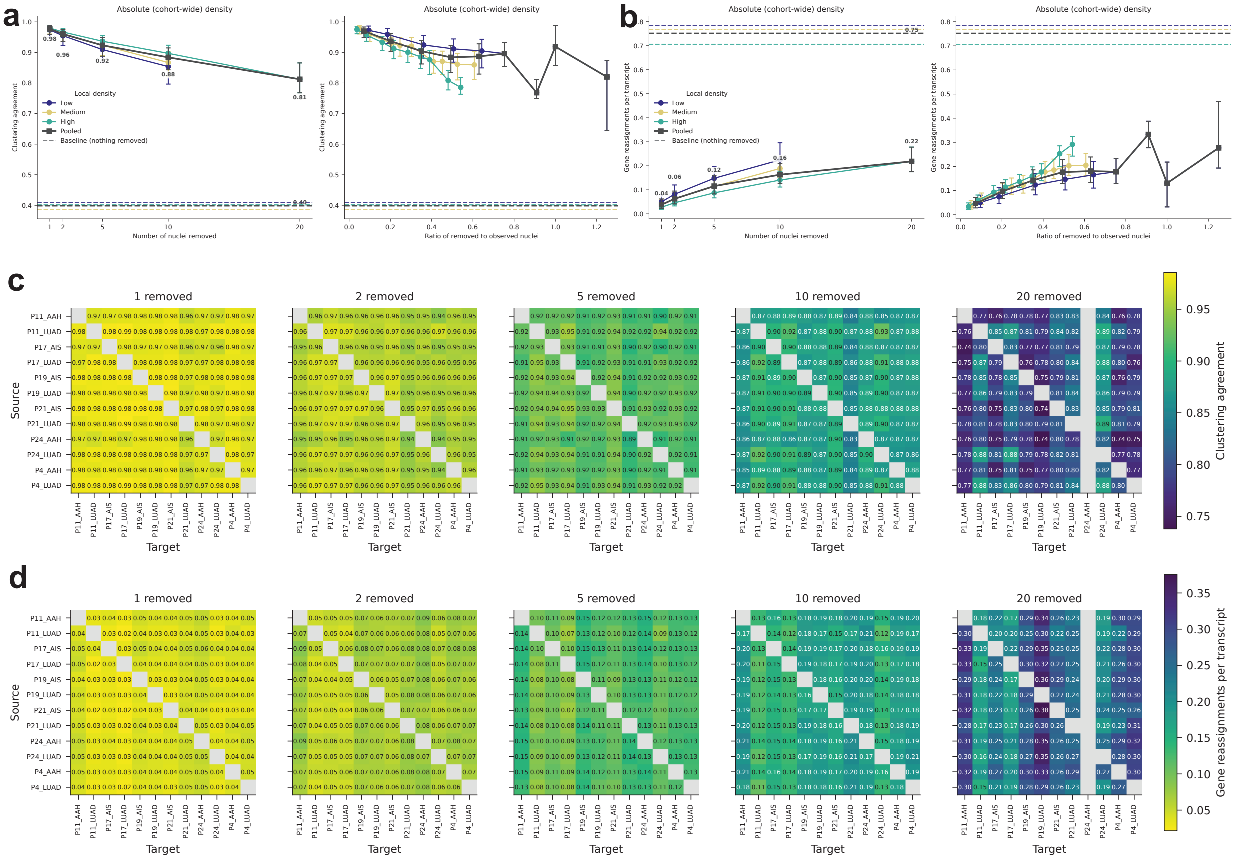


**Supplementary Figure 10: Ebb&Flow clusters consistently in nuclear ablation simulations.**

Nuclear ablation experiments pooled over 132 ordered pairs of 12 lung tissue Xenium Prime 5K samples. **(a, b)** Agreement between the full and ablated runs plotted against the number of nuclei removed (left) and the ratio of removed to observed nuclei (right). Experiments are stratified by local nuclear density (density tertiles are denoted low, medium, high). Points are medians, error bars are interquartile ranges, and labeled values give pooled median values. Dashed lines depict the same metric between the platform segmentation and the full Ebb&Flow run. **(a)** Clustering agreement as adjusted Rand index (ARI). Higher is better. **(b)** Gene reassignments per transcript as Hungarian-matched gene-count L1 distance divided by transcript count. Lower is better. **(c, d)** Median clustering agreement (c) and gene reassignments per transcript (d) for each source and target sample pair, broken down by number of nuclei removed. Gray cells were not computed (source = target) or had no experiments at that number of nuclei removed.

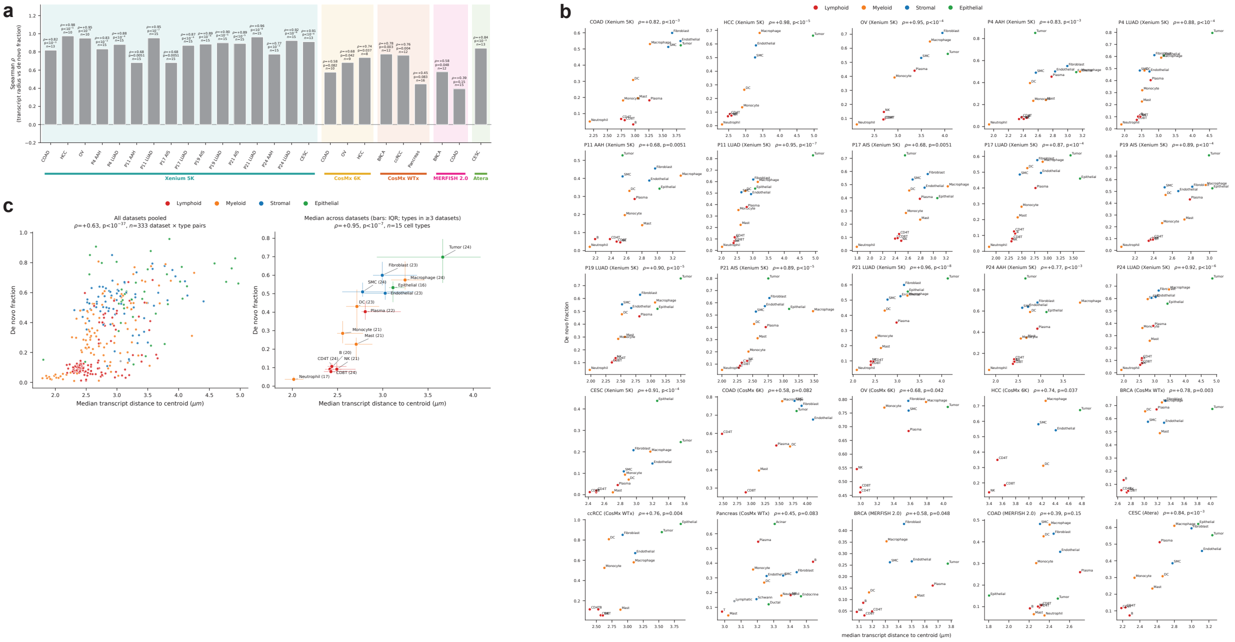


**Supplementary Figure 11: De novo cell fraction versus cell size.**

Cell size is computed as the median over platform segmentation cells of each cell's mean transcript-to-centroid distance. De novo fraction is computed as the fraction of Ebb&Flow cells that are de novo. Only cells that were marker-confirmed for the assigned label were used. For each sample, all cell types with fewer than 100 nucleus-anchored Ebb&Flow/platform segmentation cells were dropped. **(a)** Spearman $\rho$ between cell size and de novo fraction, broken down by sample. $n$ denotes the number of cell types in the sample. **(b)** Per-sample scatterplot comparing de novo fraction versus cell size. **(c)** Left: all sample/type pairs pooled. Right: per-type median across datasets with interquartile-range bars, for cell types in $\geq 3$ datasets. In all plots, $\rho$ denotes Spearman's $\rho$ and $p$-values are two-sided.

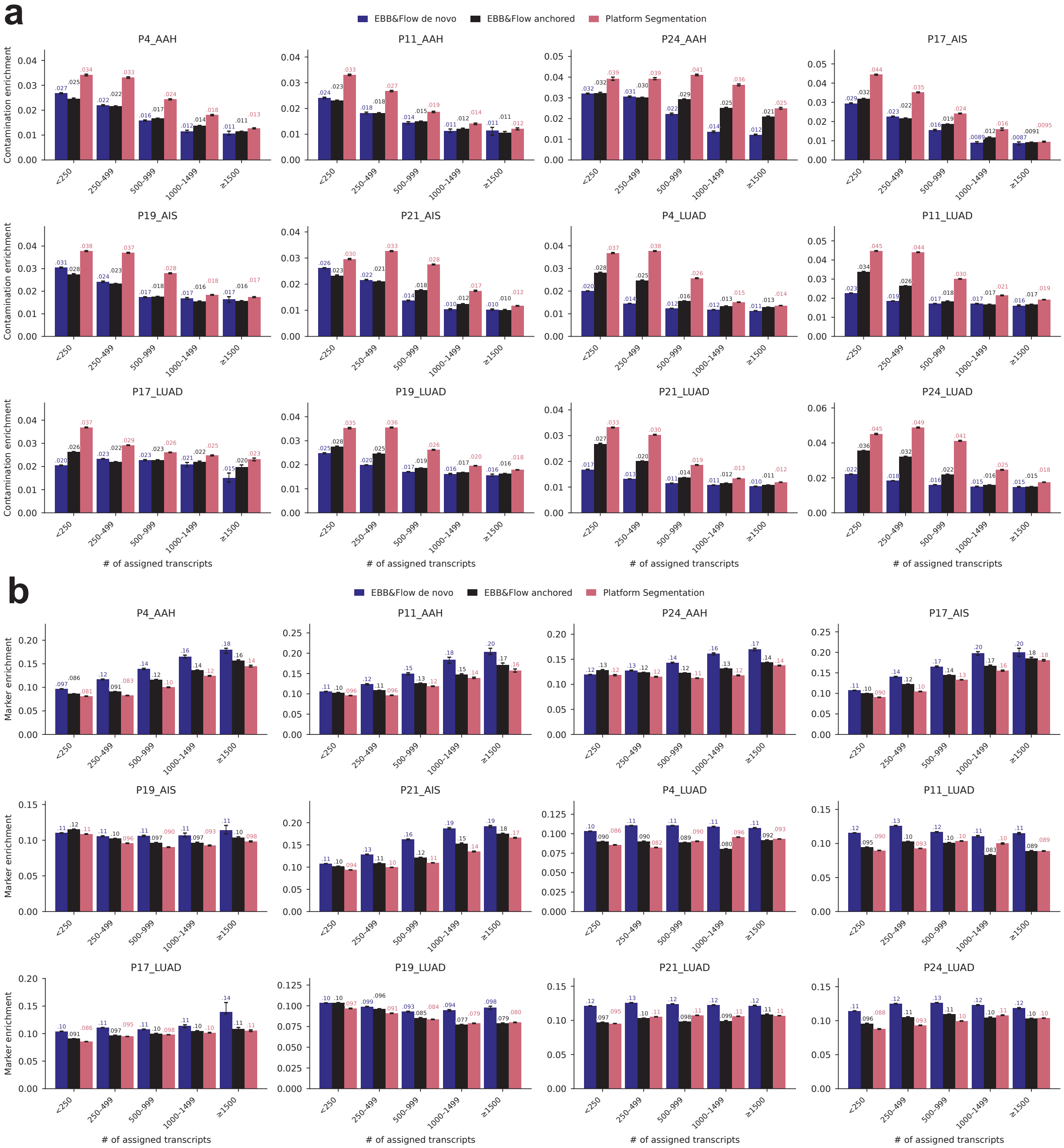


**Supplementary Figure 12: Quality of de novo cells broken down by tissue sample.**

**(a)** Contamination enrichment and **(b)** marker enrichment for Ebb&Flow de novo (indigo), Ebb&Flow nucleus-anchored (black) and platform segmentation (red) cells in a cohort of 12 lung tissues imaged with Xenium Prime 5K. Cells are binned by number of assigned transcripts. Bars show medians with 95% bootstrap CIs. Bins with fewer than 30 cells are omitted.

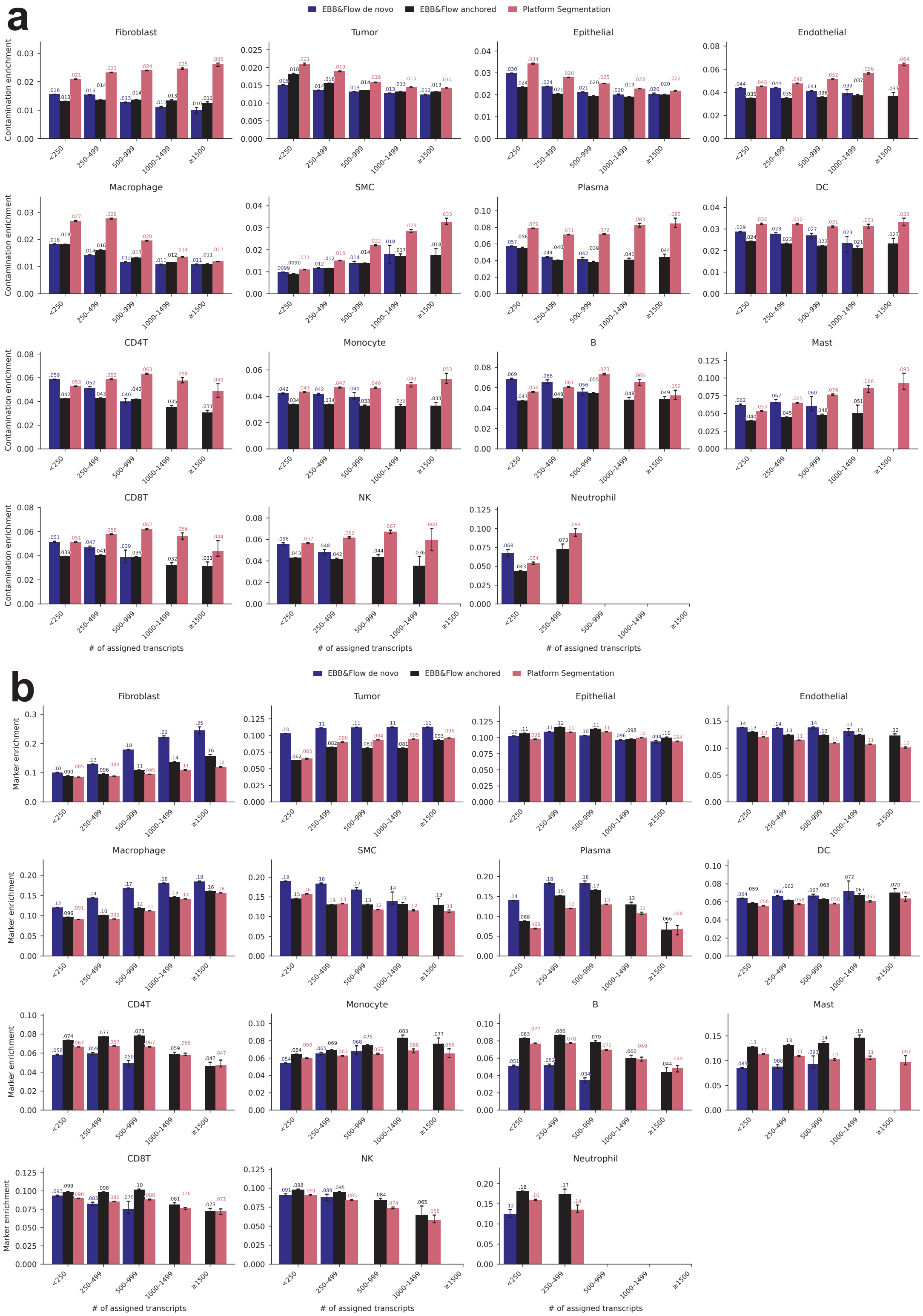


**Supplementary Figure 13: Quality of de novo cells broken down by cell type.**
Same as Supplementary Fig. 12 but broken down by cell type.

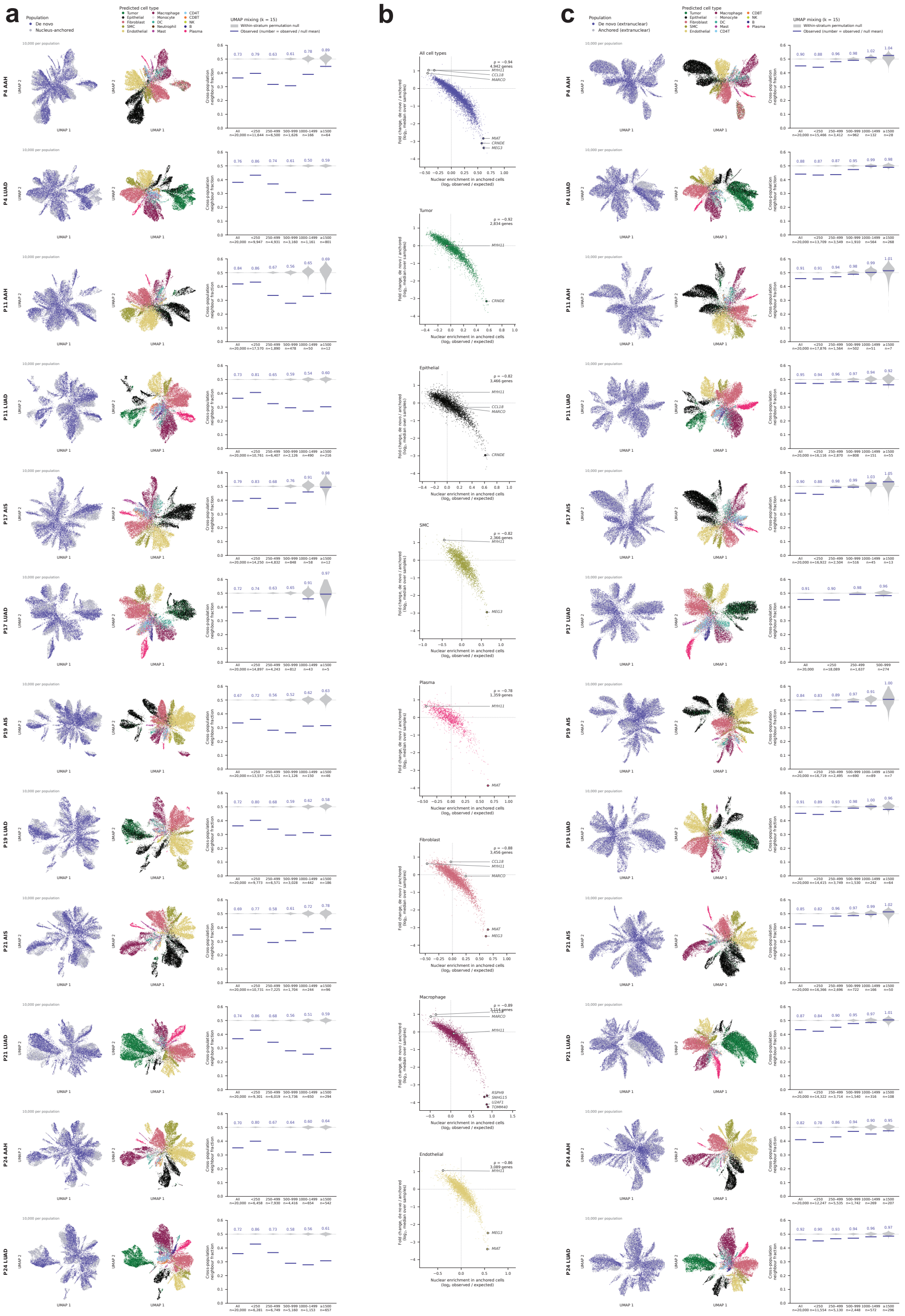



**Supplementary Figure 14: UMAPs of de novo and nucleus-anchored cells.**

**(a)** Left and middle: joint UMAP of 10,000 de novo and 10,000 nucleus-anchored cells with full-cell profile, drawn in equal numbers for each cell type label/transcript-count stratum. Colored by population (left) and predicted cell type (middle). Right: fraction of each cell's 15 nearest UMAP neighbors from the other population, by transcript-count bin. Bars are observed values. Violins denote null from 1,000 within-stratum label permutations. Numbers denote ratio of observed values over null mean. **(b)** Per-gene $\log_2$ fold change (de novo / anchored, median over samples) versus nuclear enrichment in anchored cells ($\log_2$ observed / expected nuclear transcripts). $\rho$ denotes Spearman correlation. **(c)** Same as (a), except cell profiles were restricted to non-nuclear transcripts.

| Sample | Tissue | Platform | Source | Reference |
| --- | --- | --- | --- | --- |
| COAD | Colorectal adenocarcinoma | Xenium Prime 5K | SPATCH[19] | SPATCH[19] |
| HCC | Hepatocellular carcinoma | Xenium Prime 5K | SPATCH[19] | SPATCH[19] |
| OV | Ovarian cancer | Xenium Prime 5K | SPATCH[19] | SPATCH[19] |
| CESC | Cervical cancer | Xenium Prime 5K + 100 custom probe add-on | 10x Genomics[20] | 10x Flex[23] |
| COAD | Colorectal adenocarcinoma | CosMx 6K | SPATCH[19] | SPATCH[19] |
| HCC | Hepatocellular carcinoma | CosMx 6K | SPATCH[19] | SPATCH[19] |
| OV | Ovarian cancer | CosMx 6K | SPATCH[19] | SPATCH[19] |
| BRCA | Breast cancer | CosMx WTx | Bruker[21] | Chen et al.[24] |
| ccRCC | Clear cell renal cell carcinoma | CosMx WTx | Bruker[21] | Krishna et al.[26] |
| Pancreas | Healthy pancreas | CosMx WTx | Bruker[21] | Mereu et al.[27] |
| BRCA | Breast cancer | MERFISH 2.0 | Vizgen[22] | Chen et al.[24] |
| COAD | Colorectal adenocarcinoma | MERFISH 2.0 | Vizgen[22] | Pelka et al.[25] |
| CESC | Cervical cancer | Atera | 10x Genomics[18] | 10x Flex[23] |
| P4_AAH | Lung, AAH | Xenium Prime 5K + 100 custom probe add-on | Peng et al.[9] | LuCA[28] |
| P4_LUAD | Lung, LUAD | Xenium Prime 5K + 100 custom probe add-on | Peng et al.[9] | LuCA[28] |
| P11_AAH | Lung, AAH | Xenium Prime 5K + 100 custom probe add-on | Peng et al.[9] | LuCA[28] |
| P11_LUAD | Lung, LUAD | Xenium Prime 5K + 100 custom probe add-on | Peng et al.[9] | LuCA[28] |
| P17_AIS | Lung, AIS | Xenium Prime 5K + 100 custom probe add-on | Peng et al.[9] | LuCA[28] |
| P17_LUAD | Lung, LUAD | Xenium Prime 5K + 100 custom probe add-on | Peng et al.[9] | LuCA[28] |
| P19_AIS | Lung, AIS | Xenium Prime 5K + 100 custom probe add-on | Peng et al.[9] | LuCA[28] |
| P19_LUAD | Lung, LUAD | Xenium Prime 5K + 100 custom probe add-on | Peng et al.[9] | LuCA[28] |
| P21_AIS | Lung, AIS | Xenium Prime 5K + 100 custom probe add-on | Peng et al.[9] | LuCA[28] |
| P21_LUAD | Lung, LUAD | Xenium Prime 5K + 100 custom probe add-on | Peng et al.[9] | LuCA[28] |
| P24_AAH | Lung, AAH | Xenium Prime 5K + 100 custom probe add-on | Peng et al.[9] | LuCA[28] |
| P24_LUAD | Lung, LUAD | Xenium Prime 5K + 100 custom probe add-on | Peng et al.[9] | LuCA[28] |

**Supplementary Table 1:** Benchmark datasets.
